# Sparse anchoring and local junction resolution enable rapid and accurate spliced mapping of long-read RNA-seq in spearfish

**DOI:** 10.64898/2026.12.02.770884

**Authors:** Rob Patro

## Abstract

Long-read RNA sequencing analyses usually start by mapping reads to a reference genome with a spliced aligner before transcript assembly or quantification. Conventional spliced aligners compute full base-level alignments across the entire read, running expensive dynamic programming across long introns and inside exons even where seed matches already fix exon placement.

We introduce spliced genome mapping in `spearfish`. Sparse seeds from locally consistent parsing generate anchors that position most exons without examining their interior bases. After chaining anchors across introns, `spearfish` inspects read sequence only where local ambiguity remains: the short stretch of bases spanning a junction between two anchors, gaps where an internal exon lacks an anchor, unanchored read ends, and competing loci for the same read. Unanchored exons are recovered from denser index structures queried strictly within a single intron, an annotation can be supplied at mapping time without rebuilding the index, and base-level exon alignments are computed on request.

On simulated human reads, `spearfish` recovers the exact intron chain for 75.4 to 94.4% of reads without an annotation (`minimap2`: 72.7 to 93.6%) and 91.1 to 97.6% with one (`minimap2`: 85.1 to 94.4%). Across eleven experimental human and mouse ONT and PacBio datasets, `spearfish` yields a higher fraction of spliced reads with exclusively annotated junctions than `minimap2`, both without and with an annotation. Transcript abundances estimated by `oarfish` from `spearfish` mappings have lower error than those from `minimap2` alignments on every simulated human and mouse set, and IsoQuant models built from `spearfish` alignments contain 11 to 27% fewer false novel transcripts while recovering at least as many true ones. `spearfish` uses 41 to 83 times less CPU time than `minimap2` and 6.9 to 12 times less than `bonefish` on simulated reads (11 to 23 times and 3.7 to 5.1 times on experimental reads), with at most 60% of their peak memory.

## 1 Introduction

Long-read RNA sequencing generates reads that span multiple exons of a transcript, and frequently full-length isoforms. To analyze these reads against a reference genome, a spliced aligner maps each read to a genomic locus, a transcript strand, and an ordered sequence of aligned genomic intervals (called *exon blocks*) separated by introns. Both transcript discovery tools [1, 2] and genome-guided quantification methods [3] rely on the accuracy of these spliced alignments. Currently, `minimap2` [4, 5] is the standard aligner for this task. In our benchmarks (Section 3.11), `minimap2` requires roughly 6.5 CPU milliseconds per simulated ONT read, or nearly two CPU hours per million reads, making spliced alignment the computational bottleneck of many long-read RNA-seq pipelines.

Conventional seed-and-chain aligners first identify short exact matches (*anchors*) shared by the read and the genome, link colinear anchors into a chain, and then run base-level dynamic programming across the entire read. That alignment covers both exon interiors, where consecutive anchors already pinpoint the alignment within a few bases, and introns, where dynamic programming must locate a splice junction across tens of kilobases of intervening genomic sequence absent from the read. How runtime divides between chaining and base-level alignment depends on both the read type and the alignment mode. For long genomic ONT reads, chaining accounts for up to two-thirds of `minimap2`′s runtime, whereas for PacBio reads base-level alignment accounts for 65 to 80% [6, 7]. Although no published profile breaks down `minimap2`′s spliced mode, its configuration shifts the computational burden heavily onto base-level dynamic programming. In spliced mode, `minimap2` uses denser seeds, disables banded alignment, and by default aligns each chain twice (once per transcript strand), making spliced mapping several times slower than genomic alignment [4]. Consistent with this, profiling of an implementation reproducing `minimap2`′s output in the `bonefish` repository shows that 85 to 86% of alignment-stage runtime on ONT cDNA and direct RNA reads goes to filling intron-spanning gaps between anchors [8]. Several aligners have targeted parts of this overhead. `bonefish` [8], derived from rammap [9], compresses introns prior to alignment and aligns most unannotated cDNA chains in a single pass across both transcript strands. Earlier methods modified other stages. GMAP [10] and STAR [11] introduced specialized seeding and stitching strategies, deSALT [12] constructs exon skeletons before refinement, `uLTRA` [13] chains seeds directly against annotated exons to improve short-exon sensitivity, and two-pass workflows filter candidate junctions between mapping rounds [14]. Even with these optimizations, all of these aligners still compute base-level alignments across the entire read.

In practice, very little of a read needs base-level alignment to determine its spliced structure. Downstream transcript assemblers and quantifiers primarily use a read’s genomic locus, transcript strand, and exon-block boundaries (equivalently, its ordered list of intron coordinates, or *intron chain*). Within an exon, two consecutive anchors separated by the same distance on the read and on the genome already fix the exon’s placement, so aligning the bases between them leaves the reported block coordinates unchanged. The remaining uncertainties are few and strictly local: where the splice junction falls within the few tens of read bases between two anchors that flank an intron; whether an unanchored exon lies hidden inside that intron; whether the read extends across an additional junction past its outermost anchors; and which genomic locus fits best when multiple candidates compete for the same read. Each of these questions involves at most tens of read bases or a comparison that can be confined to ambiguous reads, and none requires dynamic programming across an intron.

Here we present a spliced genome mapping mode for `spearfish` built around these local questions. In its original transcriptome mode, `spearfish` [15] maps long reads rapidly using seeds from locally consistent parsing (LCP) [16] by computing only what can affect the reported output. The spliced genome mode extends that design principle to genomic mapping. We retain sparse LCP seeds for whole-genome lookup so that the primary seed table remains compact and fast to query. Because sparse seeds can miss short exons and are disrupted by splice junctions, the index includes two auxiliary structures that are queried only within a single candidate intron: a table of shorter, denser lower-level LCP seeds stored in genomic order, and the packed genome sequence itself, which supports fast word-level searches for splice sites. A list of annotated junctions can be supplied at mapping time as a soft prior, but it is never required and is not stored in the index.

We evaluate `spearfish` against `minimap2`, `bonefish`, and `uLTRA` across simulated reads from four species and five error models, as well as twelve experimental datasets spanning current ONT and PacBio protocols. Without an annotation, `spearfish` recovers the exact intron chain for a higher percentage of simulated reads than every other tool on all datasets, and providing an annotation widens this advantage (Section 3.2). On experimental datasets, the fraction of spliced reads whose junctions are all annotated is at least as high for `spearfish` as for `minimap2` (Section 3.4). Downstream transcript quantification from `spearfish` mappings matches or improves upon `minimap2` (Section 3.6), and transcript models assembled by IsoQuant from `spearfish` alignments contain fewer false novel isoforms (Section 3.7). At the same time, `spearfish` uses 11 to 83 times less CPU time than `minimap2`, depending on the dataset, while requiring at most 60% of the peak memory (Section 3.11).

## 2 Methods

### 2.1 Overview

A spliced alignment consists of a genomic locus, a transcript strand, and an ordered list of exon blocks separated by introns. The mapping pipeline in `spearfish` is organized around a simple test: for each region of a read, could inspecting its bases change anything in that output?

Mapping proceeds in two phases. First, `spearfish` queries sparse seeds from the read against a genome index (Section 2.2) to collect exact matches (*anchors*) and chains colinear anchors into coarse exon blocks at one or more candidate loci (Section 2.3). Two consecutive anchors inside an exon lie on the same *diagonal* (meaning their genomic coordinate minus their read coordinate is constant), which already determines the exon’s placement. `spearfish` never inspects the read bases between them.

Second, `spearfish` resolves the four local regions where ambiguity remains (Figure 1): placing the exact splice junction between two anchors separated by an intron (Section 2.4); recovering unanchored internal exons when the flanking exons leave intervening read bases unexplained (Section 2.5); extending the read ends beyond the outermost anchors to detect short terminal exons and poly(A) tails (Section 2.6); and comparing base-level scores across competing loci when a read maps plausibly to more than one location (Section 2.7). Optional gene annotations are incorporated solely at mapping time as soft priors and candidate generators (Section 2.8), and base-level exon alignments are produced on demand (Section 2.9). Throughout this section we emphasize the intuition and core formulations. Exact heuristic cutoffs, window paddings, and sub-rules are enumerated in Section S6 (with the full constant reference in Section S7).

**Figure 1:**
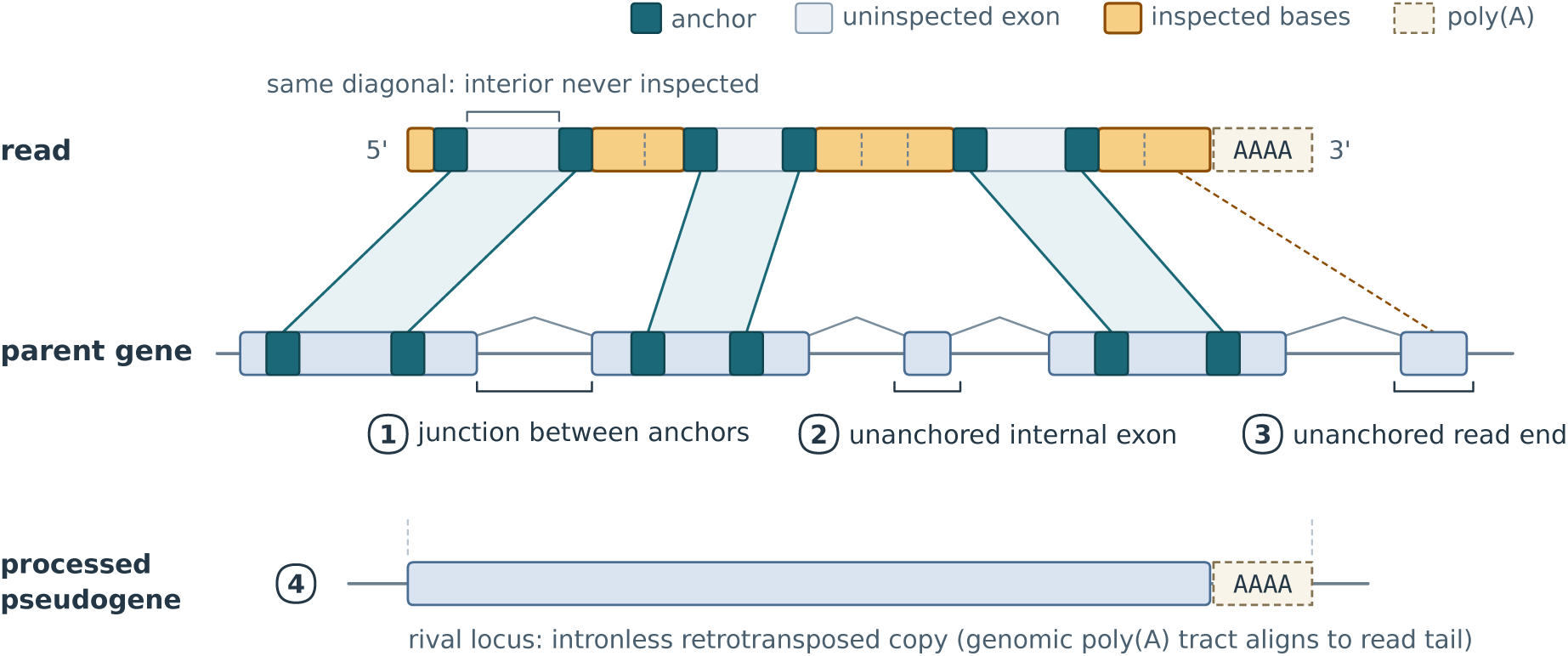
Overview of spliced mapping in `spearfish`. Sparse seeds shared by the read and genome form anchors. Anchors on one diagonal inside an exon already fix its position, so the bases between them are never inspected. After chaining anchors across introns, the mapper examines read sequence only at four local sites: (1) between two anchors flanking an intron, to place the splice junction; (2) where an internal exon lacks an anchor; (3) at unanchored read ends; and (4) when a rival locus, such as a processed pseudogene, competes for the same read. Lengths are schematic.

### 2.2 Index

Seed design for spliced genome mapping involves two conflicting goals. Locating a read quickly in a large genome favors long, sparse seeds so that the seed table stays small and few seeds occur thousands of times. Detecting a 30-base exon, by contrast, favors short, dense seeds so that at least one seed falls inside the exon despite sequencing errors. Rather than compromising between the two globally, `spearfish` separates them by scope. A sparse seed table locates candidate loci across the whole genome, while denser auxiliary structures are queried exclusively within a single intron of a candidate locus, where the search span shrinks from billions of bases to a few kilobases and even a short match is informative.

As in the transcriptome mode of `spearfish` [15], seeds are *cores* produced by locally consistent parsing (LCP) [16]. LCP recursively groups adjacent bases into short, non-overlapping substrings called cores using rules that depend only on a bounded local neighborhood (`spearfish` implements the rules of `lcptools` [17]). Because each core boundary depends only on nearby sequence, a sequencing error disrupts only the immediately surrounding cores, leaving cores elsewhere in the read identical to those in the genome. Applying the same grouping rule to the sequence of level-*k* cores yields longer, sparser level-(*k* + 1) cores, each identified by an integer *label* derived from its sequence. In practice, level-2 cores span roughly 7 to 10 bases, whereas level-3 cores span 15 to 23 bases.

The spearfish genome index stores four structures:

- *Packed genome.* All reference sequences are concatenated onto a single coordinate axis and stored at 2 bits per base, enabling fast word-level scans for splice motifs. Runs of ambiguous `N` bases are masked separately so that they generate no cores and match nothing during alignment. Otherwise, a 2-bit encoding that maps `N` to `A` would cause poly(A) tails to match assembly gaps.
- *Level-3 seed table.* A sorted lookup table mapping each level-3 core label to its genomic positions. Labels occurring more than 1,000 times in the genome are omitted to avoid repetitive seeding.
- *Positional level-2 table.* Every level-2 core stored in genomic order as a pair consisting of its genomic position and a 16-bit identifier folded from its label. Because this array is ordered by genome coordinate rather than hashed by label, `spearfish` can slice out all level-2 cores within a specific intron directly. With 65,536 possible 16-bit identifiers, a single match is uninformative genome-wide but highly specific inside one intron.
- *Level-2 pair table.* A secondary seed table indexing pairs of consecutive level-2 cores, used only as a fallback for high-error reads in which few level-3 cores remain intact (Section S4).

No transcript annotation is stored in the index, so one genome index serves both annotation-free and annotation-guided runs. Index construction proceeds in stages, writing each table to disk before allocating the next, which keeps peak build memory close to the final index size (Table S6).

### 2.3 Loci and chains

The first mapping stage identifies candidate genomic loci and must be fast because it runs on every read. A read originating from a gene shares multiple level-3 cores with that gene’s exons, and those matches cluster within the genomic span of the gene, whereas random matches elsewhere in the genome are isolated. Candidate loci therefore appear as dense clusters of shared cores along the genome.

For each read, `spearfish` extracts level-3 cores in both the forward and reverse-complement orientations and looks up their labels in the level-3 seed table. Each match between a read core and a genomic occurrence forms an anchor. By default, `spearfish` skips any core occurring more than 64 times in the genome, because highly frequent labels provide weak positional evidence. Although that cap works well for unique genes, it creates a bias for reads from multi-copy repeat families. Most cores of such a read exceed 64 occurrences, and if a repeat family has more copies on one strand than on the other, the 64-occurrence cap strips out anchors on the true orientation and leaves sparse matches on the opposite strand. To prevent this, `spearfish` counts, in each orientation, both the total number of read cores present in the genome and the subset occurring more than 64 times. Whenever the latter is at least one-third of the former in either orientation, `spearfish` recollects anchors using a higher cap of 256.

An anchor provides stronger positional evidence when its core is longer and occurs fewer times in the genome. `spearfish` therefore assigns each anchor the weight *w* = min(ℓ, 40)/(1 + ln *n*), where ℓ is the core’s span on the read and *n* is the number of genomic occurrences of its label. Within each orientation, `spearfish` sorts anchors by genomic coordinate and partitions them into maximal runs whose consecutive anchors are separated by at most 200,000 bases (the default maximum intron length). Each such run defines a candidate *locus*. `spearfish` ranks loci by total anchor weight, counting each read core at most once per locus. Counting each core once is essential because a valid alignment chain cannot reuse a read core twice. Without deduplication, a genomic region containing several tandem copies of a repeat would accumulate duplicate anchor weights and outrank the single copy from which the read originated. To avoid chaining regions that share only one or two repetitive cores with the read, `spearfish` discards loci well below the top locus weight and caps how many loci are chained per orientation when the top locus is strongly supported. For weakly seeded reads whose top locus rests on only one or two cores, `spearfish` retains a much wider set of loci and screens them against flanking genomic sequence instead (Section S6, Section S4).

Within each retained locus, `spearfish` chains colinear anchors using dynamic programming. An intron appears in anchor coordinates as a large forward jump on the genome paired with a small advance on the read. To allow long introns without penalizing them like huge deletions, the chaining penalty must transition from linear growth for small indels to nearly flat growth for introns. Specifically, for anchor *i* preceding anchor *j*, let Δ*q* and Δ*t* be the distances between their start coordinates on the read and on the genome, and let *d* = Δ*t* − Δ*q* denote the excess genomic advance over the read advance (so *d* = 0 when both anchors lie on the same diagonal). Chaining anchor *j* after anchor *i* adds newly covered read bases minus a gap penalty: 0.5 |*d*| for small |*d*| (an indel), switching to 6 + 0.5 log_2_ *d* once *d* ≥ 40 bases (an intron). Iterating over anchors in genomic order, the optimal chaining score *f_j_* ending at anchor *j* satisfies

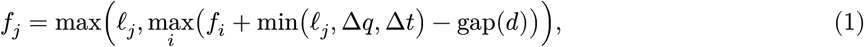

over preceding anchors *i* that also start earlier on the read (predecessor window and diagonal gap details in Section S6). The two penalty curves are intentionally discontinuous at *d* = 40 (19.5 for a 39-base indel vs. 8.7 for a 40-base intron), ensuring that chaining classifies any skip of 40 bases or more as a candidate intron. Because a locus can also contain two nearby copies of the same sequence within one maximum intron length, `spearfish` extracts additional chains from anchors remaining outside a locus’s best chain when they carry comparable weight, and retains the top-scoring chains for alignment (Section S6, Section S4). In each retained chain, every consecutive pair of anchors with *d* ≥ 40 defines a *junction* to be placed precisely, while anchors between consecutive junctions form an exon block.

Genomic skips between 40 and 59 bases require special care because they can represent either a short intron or a deletion in the read, and the prior probability of each depends on the species. In human and mouse genomes, skips under 60 bases are almost always deletions, whereas compact genomes such as *Drosophila melanogaster* contain many true introns in that range (Section 3.9). An annotation, when provided, indicates which regime applies. At the end of mapping, a genomic skip shorter than 60 bases is reported as an intron if it matches an annotated intron. Otherwise, it is reported as an intron only if it is at least 40 bases long, has canonical or semi-canonical splice dinucleotides (GT or GC at the 5′ donor end and AG at the 3′ acceptor end), and either no annotation was supplied or at least 1% of annotated introns are shorter than 60 bases. All other skips under 60 bases are merged into the surrounding exon block as deletions. Without an annotation, `spearfish` cannot distinguish compact genomes from mammalian ones, so the same splice-dinucleotide rule applies to every species. Even on human reads, an annotation-free run reports a 40 to 59 base skip flanked by GT or GC and AG as an intron.

High-error reads with few intact level-3 cores, very short reads, and filtering of chance one- or two-anchor chains are handled by fallback passes detailed in Section S4.

### 2.4 Placing a junction

Two consecutive anchors straddling an intron localize the splice junction only coarsely. Between them lie the unanchored trailing bases of the upstream exon and the leading bases of the downstream exon, typically totaling a few tens of read bases. Those intervening bases are sufficient to determine the exact splice coordinates. Because some prefix of the intervening read bases ends the upstream exon and the remaining suffix begins the downstream exon, locating the junction reduces to finding the split point and the corresponding upstream donor and downstream acceptor coordinates. Because no bases from the interior of the intron are ever aligned, the runtime of junction placement is independent of intron length.

Let the *m* read bases spanning the junction (Figure 2 a) correspond to genomic start position *t*_0_ on the upstream side and genomic end position *t*_1_ on the downstream side. Because a seed can extend a few bases past a true exon boundary by chance when the start of the intron resembles the start of the next exon, `spearfish` sets *t*_0_ and *t*_1_ inside the flanking anchors so that the exon boundary can retract into either anchor if needed (Section S6). For each candidate split point, `spearfish` aligns the prefix forward from *t*_0_ and the suffix backward from *t*_1_ within narrow bands (since indels over tens of bases cannot stray far from the diagonal, with band half-width in Section S6) and selects the split that minimizes

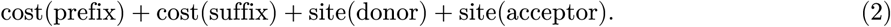

**Figure 2:**
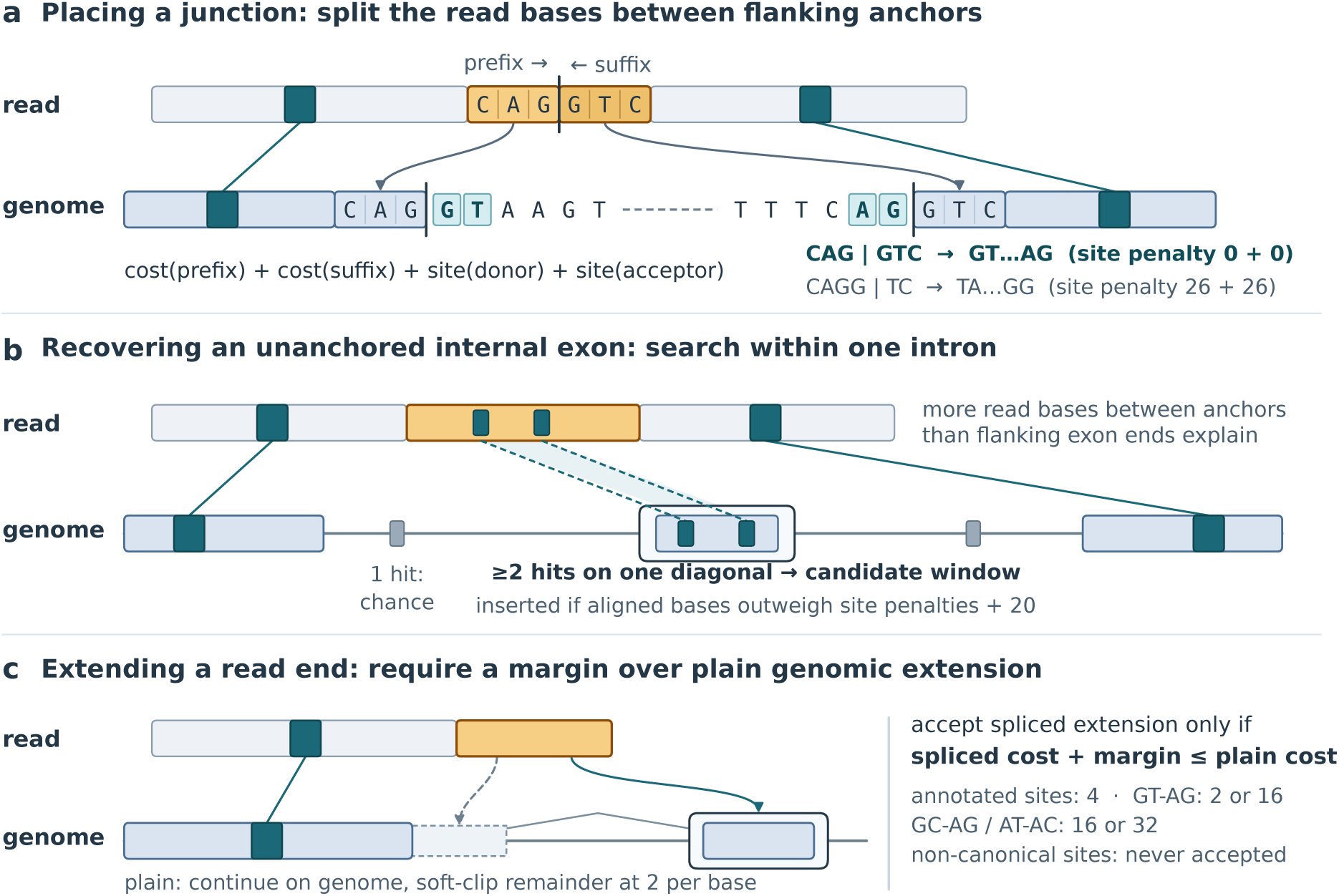
The three local sequence-inspection problems. (a) Between two anchors flanking an intron, `spearfish` splits the intervening read bases into a prefix that ends the upstream exon and a suffix that begins the downstream exon. Here two splits align equally well, and the GT-AG split has the lower splice-site cost. (b) When the intervening read bases exceed what the flanking exon ends can account for, `spearfish` searches the single intron for candidate exon windows. Two or more level-2 core matches on one diagonal form a window. (c) At a read end, `spearfish` compares a spliced extension against a plain genomic extension and accepts the junction only if it lowers the total cost by a required margin. Sequences and lengths are schematic.

All penalties in this section share the alignment-score scale used later to compare loci (Section 2.7), where each matching read base is worth 2 and has zero cost. On that scale, a mismatch has a penalty of 6, a deletion of *n* genomic bases has a penalty of 4 + 2*n*, and an insertion of *n* read bases has a penalty of 4 + 4*n* (because each inserted read base also lacks a match worth 2). When sequencing errors occur near a splice boundary, several adjacent splits often tie or nearly tie in alignment cost. The splice-site penalty terms break those ties in favor of more common eukaryotic splice motifs [18]. Each site is scored independently. A canonical GT donor or AG acceptor has a penalty of 0 (rising to 5 when the adjacent exonic base is unusual, matching the flanking-base refinement in `minimap2`), a semi-canonical GC donor has a penalty of 11, the AT donor and AC acceptor of an AT-AC intron have a penalty of 14 each, and any non-canonical dinucleotide has a penalty of 26. These penalties order splice classes by prevalence, and they were tuned by hand on the benchmark datasets rather than derived from empirical motif frequencies. Scoring AT and AC separately ensures that invalid hybrid pairs such as GT-AC do not have a low combined penalty. Thus a non-canonical junction is reported only when the read sequence fits it substantially better than any nearby canonical alternative.

Many junctions bypass dynamic programming altogether (74% on simulated HiFi reads and 20 to 50% on simulated ONT reads, Table 11). `spearfish` first extends exact matches forward from *t*_0_ for *l* bases and backward from *t*_1_ for *r* bases. Whenever *l* + *r* ≥ *m*, every split point inside the overlap has zero alignment cost, and `spearfish` immediately selects an overlap split with canonical (zero-cost) splice sites if one exists on either strand. Otherwise, `spearfish` fills the banded dynamic-programming tables.

Because splice-site dinucleotides are strand-specific (GT-AG on the forward strand appears as CT-AC on the reverse strand), the splice-site costs in Eq. 2 depend on transcript orientation. For direct RNA sequencing, the read itself is sequenced in the native transcript orientation, so the strand is known. For cDNA reads, however, reverse transcription and amplification produce reads from both strands. Rather than aligning each cDNA read twice, `spearfish` evaluates every junction under both strand orientations, sums the resulting costs per strand across the read’s junctions, and keeps the lower-cost strand. When the forward and reverse totals are close, `spearfish` defers fixing the strand until after internal-exon recovery (Section 2.5) and then searches read ends (Section 2.6) under the chosen strand. Chains with no inter-anchor junctions search read ends under both strands (Section S6).

### 2.5 Recovering unanchored internal exons

Occasionally, the best direct split in Eq. 2 still has a high cost because the read contains more bases between two flanking anchors than the ends of the adjacent exons can explain. The usual cause is an intervening internal exon with no level-3 anchor, either because the exon is short or because sequencing errors disrupted its cores. A high placement cost therefore signals that an exon may be missing inside that specific intron, while the number of unexplained read bases indicates roughly how long the missing exon must be. Because this search is confined to a single intron rather than the whole genome, `spearfish` can deploy the denser structures stored in the index (Section 2.2).

For a correct direct split, placement cost arises solely from sequencing errors among the *m* read bases, so `spearfish` flags a junction as *doubtful* whenever its optimal cost in Eq. 2 exceeds a baseline allowance plus a term proportional to *m*. For each doubtful junction, the mapper gathers candidate exon *windows* (short genomic intervals inside the intron suspected of containing the missing exon) and solves a single path-finding problem. Starting at *t*_0_ and ending at *t*_1_, the alignment may stay on the flanking exons or route through any subset of candidate windows in genomic order, separated by introns. Each inserted window adds its two splice-site penalties plus a fixed overhead of 20, ensuring that an exon is inserted only when the additional aligned read bases outweigh that penalty. The multi-exon solution replaces the direct junction whenever its total cost is lower.

Because a read with 10% error naturally has elevated alignment costs at every junction, `spearfish` adapts its stopping and escalation thresholds to the read’s own median junction cost per base (Section S6), preventing exhaustive searches at every ordinary junction of a noisy read. Candidate windows are generated from four progressively more expensive sources, each followed by a path solve, stopping as soon as the solution meets the adaptive threshold:

1. *Level-2 cores.* `spearfish` matches the read’s level-2 cores across the gap against the intron’s slice of the positional level-2 table using their 16-bit identifiers (Figure 2 b). Matches lying on nearby diagonals are clustered into candidate windows, with windows supported by two or more matches tested before isolated singletons.
2. *Annotated exons.* When an annotation is provided, any annotated exons located inside the intron are added as candidate windows.
3. *Splice-site pairs.* A very short unexplained stretch of *k* read bases (for example, a micro-exon) may contain no level-2 core at all. Because an internal exon is bounded by an upstream AG acceptor and a downstream GT donor, `spearfish` scans the packed intron sequence for AG…GT intervals of length near *k* and scores the gap sequence against each candidate. To limit chance matches, exons shorter than 10 bases are sought this way only in introns up to 20,000 bases long. In longer introns, a random match of fewer than 10 bases is more likely than the true exon.
4. *Short words and approximate scan.* For noisy gaps where exact seeds fail, `spearfish` searches for 8-mers from the gap that recur on a common diagonal within the intron and runs a bit-parallel approximate string search [19] for 32-base and 48-base gap segments within a permissive edit bound (matches only propose candidate windows for the path solver).

Because the third and fourth tiers require no seeds and scan raw intron sequence, `spearfish` invokes them only at junctions whose cost remains high relative to the read’s median. Exact threshold formulas, clustering bounds, and scan parameters are given in Section S6.

### 2.6 Read ends

Beyond the outermost anchors at the 5′ and 3′ ends of a read lie unanchored bases that either continue the terminal exon or cross one or more additional splice junctions into short terminal exon blocks lacking a level-3 core. Terminal junctions are substantially harder to place accurately than internal ones. Between two anchors, both sides of an intron are pinned. At a read end, only one side is anchored while the distal exon could lie anywhere within the maximum intron length of the last anchor. With only 15 bases left on the read and hundreds of thousands of candidate genomic positions, a random genomic match almost always exists. Accepting every terminal junction that slightly lowers alignment cost therefore introduces many spurious end splices, whereas refusing all terminal junctions truncates a large fraction of reads and misses their outermost splice sites. `spearfish` balances these errors by requiring stronger sequence evidence wherever random matches are more probable (Figure 2 c).

At each read end, `spearfish` first extends exact matches along the genome as far as possible. It then evaluates the remaining unanchored bases in fixed-size *rounds* (to bound table size, launching another round whenever a junction is found and unanchored bases remain, Section S6). Each round compares two hypotheses: a *plain* extension that continues along the current exon with the option to soft-clip (leave unaligned) the remainder at a penalty of 2 per base, and a *spliced* extension using candidate exon windows collected as in Section 2.5 (level-2 cores within reach, annotated introns, AG…GT intervals on short ends, and the bit-parallel approximate scan on longer ends). `spearfish` accepts a spliced extension only if its total cost is lower than the plain cost by at least a required *margin* that scales with the prior likelihood of the candidate junction. These margins mirror the probability of a random match. A canonical splice pair within 20,000 bases is relatively specific, a wider intron span contains proportionally more positions for a chance fit, and in our withheld-annotation simulations virtually no terminal junction on non-canonical dinucleotides was genuine, so those are rejected outright and the trailing bases remain unaligned:

| Splice-site class | Intron length (bases) | Required margin |
|---|---|---|
| all sites annotated | any | 4 |
| canonical (GT-AG) | under 20,000 | 2 |
| canonical (GT-AG) | 20,000 or more | 16 |
| semi-canonical (GC-AG or AT-AC) | under 20,000 | 16 |
| semi-canonical (GC-AG or AT-AC) | 20,000 or more | 32 |
| non-canonical (any other) | any | never accepted |

Note that when an annotation is loaded, unannotated sites already include an unannotated-site penalty inside the compared cost (Section 2.8), so the margin of 2 for an unannotated canonical pair is strictly harder to pass than the margin of 4 for annotated sites. Additional margin rules for approximate-scan candidates and unusual flanking bases are detailed in Section S6.

Two boundary refinements improve accuracy on experimental reads. First, cDNA and direct RNA reads frequently terminate in a non-genomic poly(A) tail (or a leading poly(T) stretch on antisense cDNA reads). Because the terminal candidate searches above depend on the length of the unexplained end, counting a 30-base poly(A) tail as unexplained exon sequence would suppress the short-exon splice-site search for a tiny genuine terminal exon immediately preceding the tail. `spearfish` therefore detects terminal `A` or leading `T` runs and truncates the search window at the tail boundary, leaving the tail unaligned, and skips terminal junction search altogether when the remaining end is a low-complexity homopolymer stretch that would match many acceptor sites by chance. Second, whenever a read end requires an additional extension round, the next round retracts slightly into the exact-matching prefix of the previous round. Otherwise, if the last few bases of an exon happen to match the start of the adjacent intron, `spearfish` would be forced to place a shifted junction. Exact tail-detector, homopolymer, and retraction thresholds are given in Section S6.

### 2.7 Choosing among loci

Many reads map to a single well-supported locus (67 to 89% of mapped simulated reads and 49 to 88% of mapped experimental reads, Table 11), and for those reads `spearfish` never computes base-level scores inside exons because no selection decision depends on them. Comparable full-read scores are needed only when two or more candidate loci compete for a read, or when a lone locus has few anchors and may be a spurious match (for example, a lone unspliced hit on only a few anchors, or a sparsely anchored spliced chain assembled by chance across a 200 kb span, with exact cutoffs in Section S6). In those cases, `spearfish` aligns every exon block of each candidate locus in a narrow band using the affine gap costs from Section 2.4, computes each candidate’s score as twice its aligned read bases minus its alignment and splice-site costs, discards low-scoring hits, and selects the highest-scoring hit as primary.

Two additional screens handle multi-copy repeat families and non-reference reads (Section S6). First, repeat families with many near-identical copies can yield more qualifying chains than `spearfish` converts into full alignments, and their chaining scores are nearly tied. Whenever many chains qualify, `spearfish` pre-ranks them by a fast, alignment-free count of matching read bases along anchor diagonals so that the true source copy outranks diverged paralogs before alignment. Second, reads that do not originate from the reference (contaminants, reads from another species, or overly noisy reads) can still produce weak chance hits with few anchors and poor sequence similarity between them. To separate genuine noisy reads from chance matches, `spearfish` sets stricter alignment-score requirements when a hit has few anchors. A low-scoring primary hit on few anchors is kept only if its score exceeds the background expected by chance for a read of that length in a genome of that size. `spearfish` also filters out scored low-anchor lone hits whose score per covered read base is too low, as well as low-complexity simple-repeat hits. Because a low-complexity stretch composed mostly of two nucleotides matches genomic repeats in either reading direction, `spearfish` also discards any weak best hit that spans only a small, two-nucleotide-dominated fraction of the read (anchor thresholds, the chance-match floor, and both repeat-filter limits are given in Section S6).

Downstream tools such as IsoQuant filter alignments using mapping quality (MAPQ), which should reflect the probability that the primary alignment is at the true locus. We calibrated `spearfish`’s mapping quality empirically on simulated reads. Because the evidence of misplacement differs between a lone hit (which has no competing score lead, so reliability depends on anchor count and read coverage) and a hit with a rival (where the score lead over the runner-up and the number of rivals dominate), we fitted two logistic regression models estimating the misplacement probability *p* across twelve simulated datasets from human, mouse, and fly (Section S5). `spearfish` records the raw Phred-scaled estimate, −10 log_10_ *p* clamped to 0 to 60, in a `cq` tag on each primary alignment. Because standard downstream thresholds (such as MAPQ 5, 10, or 20) were calibrated for aligners whose low MAPQ values correspond to much higher error rates, `spearfish` reports the raw estimate unchanged from 26 upward and applies a piecewise-linear compression below 26, assigning 0 to exact ties and capping short low-anchor chance matches at 3 (Section S5). The resulting scale is evaluated in Section 3.8.

For users willing to trade modest runtime for higher sensitivity on difficult or weakly seeded reads, `--sensitive` widens the candidate locus and chain limits and relaxes the low-anchor sequence screen (Section S5). To limit runtime overhead, `spearfish` initially builds chains below the default thresholds without terminal junction extension (Section 2.6) and rebuilds them in full only when their score comes close to the best hit (Section 3.11).

One recurring multi-locus conflict requires an explicit rule: competition between a multi-exon parent gene and a *processed pseudogene* (an intronless copy of a spliced mRNA retrotransposed back into the genome). Every read from the parent gene shares exons with the processed pseudogene, and a raw comparison of alignment scores is systematically biased toward the pseudogene for two reasons unrelated to the read’s true origin. First, the read aligns across the pseudogene as a single contiguous block, avoiding the small alignment penalties caused by sequencing errors near splice junctions at the parent gene. Second, because retrotransposition copies a polyadenylated transcript, processed pseudogenes frequently retain a genomic poly(A) tract, so the read’s own poly(A) tail aligns to the pseudogene while remaining soft-clipped at the parent gene. Together, these artifacts inflate the pseudogene’s raw score by an amount that grows with poly(A) tail length and junction count, while remaining well under 10% of the total score for reads of typical length. By contrast, a read genuinely transcribed from a diverged processed pseudogene is expected to align with fewer edits along the transcript body itself.

Accordingly, `spearfish` applies a two-part rule corresponding to both halves of that argument. First, the unspliced hit’s score advantage must fall within what the two artifacts can explain, meaning it scores at least as high as the spliced hit by no more than 10%. Second, the spliced hit must align at least as well over the shared read sequence, verified either by a higher or equal score per aligned read base, or by the unspliced hit covering a superset of the spliced hit’s read interval (as occurs when the unspliced hit extends into the poly(A) tail) while the spliced hit has no higher total alignment cost (Section S6). Whenever both conditions hold, `spearfish` prefers the spliced hit. A read genuinely transcribed from a processed pseudogene that is nearly identical to its parent gene across the read’s span also satisfies both conditions and will be assigned to the parent gene. We have not measured how frequently that occurs. We test this rule directly on experimental cDNA reads in Section 3.5 by trimming poly(A) tails prior to mapping.

### 2.8 Optional annotation of known junctions

When the user supplies a BED or GTF annotation at mapping time, `spearfish` treats known splice sites and exons as a soft prior and candidate generator rather than a hard constraint, so unannotated junctions clearly supported by read sequence are still reported. The annotation may contain transcript models (GTF, GFF3, or BED12) or a plain list of introns (one per line, as used by `minimap2`). An intron list provides no exon intervals, so the exon-window candidates described below are unavailable in that mode. Providing an annotation modifies five stages (exact penalties and window bounds in Section S6):

- *Junction placement.* In Eq. 2, an annotated splice site has zero site cost (with the one exception described next), whereas an unannotated site has its dinucleotide motif cost plus an additional unannotated penalty that scales with read noise (estimated from the fraction of the read covered by anchors). On noisy reads, base errors adjacent to a junction frequently make a nearby unannotated site match as closely as the true annotated site, so the read provides weaker evidence for a novel splice boundary.
- *Neighboring annotated sites.* Many genes have two annotated donor sites, or two annotated acceptor sites, a few bases apart, each used by a different isoform. If both had zero cost, the two would differ only in how well the read bases next to the junction fit, and on a noisy read a single error there is enough for the junction to be placed at the neighboring site. The read then matches an isoform it did not come from, and a quantifier assigns it to a transcript that may not be expressed. Of two such sites, the one with the standard splice motif is correct more often. When another annotated site of the same kind lies within 30 bases, `spearfish` therefore assigns an annotated site the motif cost it would have as an unannotated site, capped at 5. This cost scales with read noise, from zero on clean reads to the full value on noisy reads. `spearfish` does not apply it in the terminal search past the outermost anchors (Section 2.6), where adding that penalty would leave a clipped read end scoring better than a true annotated intron.
- *Internal exon recovery.* Annotated exons lying inside a doubtful intron are added as candidate windows (Section 2.5). If seed-derived windows still leave the junction poorly explained, `spearfish` also evaluates the annotated exons alone without the usual per-exon overhead. In addition, annotated micro-exons are checked at every junction that does not align cleanly by exact extension, because a tiny missing exon encoded as a short insertion has too small a penalty to trigger the doubtful-junction threshold.
- *Read ends.* When a short stretch remains unexplained at a read end, `spearfish` first tests annotated introns starting near the end of the plain extension with reduced per-exon overhead and zero required margin, falling back to the general terminal search (margin 4 for annotated sites, Section 2.6) otherwise.
- *Re-examining unannotated pairings of annotated sites.* Because the site cost of an annotated splice site does not depend on its partner, Eq. 2 assigns the same site cost to an annotated intron and to a cross-pairing that joins the donor of one annotated intron to the acceptor of another. Near a true annotated intron, such a cross-pairing is often a sequencing-error artifact. On simulated reads, roughly half of all unannotated junctions reported within 10 bases of an annotated intron are false positives. After building each hit, `spearfish` therefore inspects every reported junction whose donor and acceptor are each annotated individually but do not form an annotated intron together, compares its local flanking edit distance against every annotated intron within 10 bases at both ends, and moves the junction to the best annotated candidate unless the reported junction fits clearly better (Section S6). Junctions involving at least one unannotated splice site are left untouched, preserving novel splice-site discovery.

### 2.9 Base-level alignment and output

Exon-block coordinates alone are sufficient for transcript quantification and for most isoform assemblers, and `spearfish` outputs them by default in PAF, SAM, or BAM format alongside the inferred transcript strand and, for each junction, a single-letter tag recording which recovery stage produced it. When base-level CIGAR strings are requested, `spearfish` aligns each exon block individually. This adds little runtime because both ends of every block and all exact-matching interior anchor seeds are already fixed, so `spearfish` aligns only the short intervals between consecutive fixed points using the wavefront algorithm [20], which runs in time proportional to interval length and alignment score rather than quadratic in interval length. Introns are never aligned across.

Reads are processed in parallel batches with thread-local working memory. All alignments for a given read are written together, while batches are written as they finish, so output read order can vary across runs although the alignments themselves are deterministic. Banded dynamic-programming rows for junction placement, read-end extension, and exon scoring are accelerated with SIMD vector kernels selected at runtime (AVX-512 or AVX2 on x86-64, NEON on arm64), all producing identical DP tables.

## 3 Results

### 3.1 Experimental setup

We benchmarked four spliced long-read mappers: `spearfish` 0.4.0, `minimap2` 2.31-r1302, `bonefish` 0.5.0, and `uLTRA` 0.3.0. Each tool was run with the preset recommended by its documentation for each sequencing protocol (exact command lines in Section S8). Where supported, we evaluated every mapper under three annotation regimes: no annotation, the complete reference annotation, and a reduced annotation with 20% of transcripts withheld. Because `uLTRA` requires an annotation to build its index, it was evaluated only in the two annotated regimes. Human and mouse benchmarks use GRCh38 with GENCODE v50 and GRCm39 with GENCODE vM39 [21], respectively. Section 3.9 and Section 3.10 extend the evaluation to *D. melanogaster* and zebrafish.

For simulated benchmarks, we generated 500,000 reads per dataset from annotated transcripts across five error profiles: PBSIM3 [22] with ONT error models at 95% and 90% mean accuracy and with a PacBio HiFi model, plus Trans-NanoSim [23] models trained on experimental human PCR cDNA and direct RNA data. Simulated reads lack synthetic poly(A) tails in the primary benchmark, and Section S3 evaluates three of these datasets with realistic tails appended. Because the true genomic exon coordinates are known for every simulated read, our primary accuracy metric is the percentage of reads with an *exact intron chain*: the primary alignment falls at the true genomic locus and reproduces every true intron base for base, with no missing or extraneous introns (for unspliced reads, an exact match requires reporting no introns). This metric is strict and directly governs downstream isoform reconstruction.

For benchmarks on experimental data, we took the first 59,694 to 200,000 reads from eleven public sequencing runs covering current chemistries: ONT R10.4.1 cDNA, ONT RNA004 direct RNA, PacBio Iso-Seq, and PacBio Kinnex (accessions and read lengths in Section S9). Because ground-truth alignments are unknown for experimental reads, we report the percentage of spliced reads whose reported junctions are all present in the reference annotation. Accurate junction placement raises this fraction, whereas shifted or spurious splice sites lower it.

All experiments were executed on a single server with one AMD EPYC 9555 processor (64 cores, 128 hardware threads, 3.2 GHz base frequency with boost to 4.4 GHz, and 256 MB of L3 cache) and 395 GB of RAM, running Red Hat Enterprise Linux 9.9 (kernel 5.14) with transparent huge pages enabled. Reads, indexes, and output were stored on a single 7.68 TB Kingston DC3000ME NVMe solid-state drive formatted with XFS.

### 3.2 Intron chains on simulated reads

Across all five simulated human datasets, `spearfish` recovers more exact intron chains than every competing tool, both without and with an annotation (Table 1 and Figure 3 a). Without an annotation, `spearfish` leads `minimap2` by 0.9 percentage points on HiFi reads and by 1.7 to 3.6 percentage points across the four ONT datasets. As read accuracy drops, exact-chain recovery declines for every mapper (from 94% on HiFi to 75% at 90% ONT accuracy for `spearfish`) because even a single misplaced splice boundary among ten introns disqualifies the entire read.

**Figure 3:**
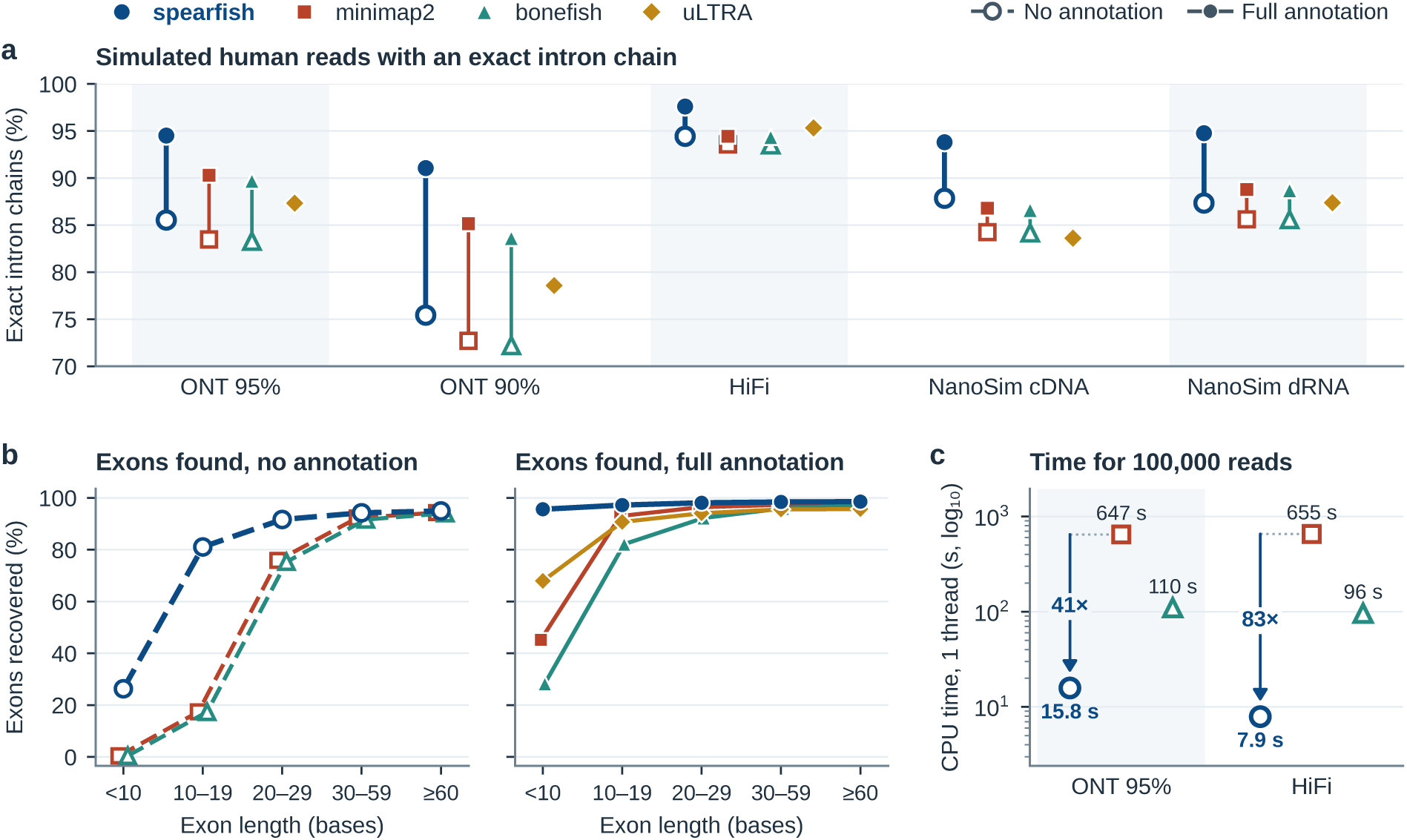
Spliced mapping accuracy and runtime on human datasets. (a) Percentage of simulated human reads with an exact intron chain without an annotation (open markers) and with the full annotation (filled markers). `uLTRA` requires an annotation. (b) Percentage of internal exons recovered with both boundaries exact, binned by exon length, on simulated ONT reads at 95% accuracy. (c) Single-threaded CPU time to map 100,000 simulated reads without an annotation.

**Table 1:** Percentage of simulated human reads with an exact intron chain, stratified by read model, annotation regime, and mapper. The highest value in each row is in bold. `uLTRA` does not support annotation-free mapping.

| **Reads** | **Annotation** | **spearfish** | **minimap2** | **bonefish** | **uLTRA** |
|---|---|---|---|---|---|
| ONT, 95% | none | **85.53** | 83.48 | 83.29 | n/a |
|  | full | **94.51** | 90.29 | 89.70 | 87.33 |
|  | a fifth withheld | **93.92** | 89.74 | 89.16 | 87.14 |
| ONT, 90% | none | **75.43** | 72.71 | 72.20 | n/a |
|  | full | **91.05** | 85.14 | 83.62 | 78.58 |
|  | a fifth withheld | **90.27** | 84.65 | 83.13 | 78.37 |
| HiFi | none | **94.43** | 93.57 | 93.53 | n/a |
|  | full | **97.59** | 94.43 | 94.35 | 95.33 |
|  | a fifth withheld | **97.27** | 94.11 | 94.03 | 95.12 |
| NanoSim cDNA | none | **87.84** | 84.25 | 84.17 | n/a |
|  | full | **93.80** | 86.79 | 86.61 | 83.61 |
|  | a fifth withheld | **93.32** | 86.36 | 86.17 | 84.32 |
| NanoSim dRNA | none | **87.34** | 85.60 | 85.59 | n/a |
|  | full | **94.76** | 88.78 | 88.71 | 87.37 |
|  | a fifth withheld | **94.27** | 88.40 | 88.33 | 87.31 |

Supplying the reference annotation improves every mapper and widens `spearfish`’s lead to 3.2 to 7.0 percentage points over `minimap2`. Whereas `minimap2` and `bonefish` incorporate annotated junctions solely as scoring bonuses within alignments already explored by dynamic programming, `spearfish` also uses annotated exons and introns as explicit search candidates wherever read bases remain unexplained (Section 2.8). That difference has its largest impact at short exons and unanchored read ends. Because `spearfish` reads exon intervals as well as introns from the annotation whereas `minimap2` and `bonefish` read only introns, we also tested supplying `spearfish` solely with the list of 696,803 distinct annotated introns. Exact intron-chain recovery drops by only 0.06 to 0.52 percentage points (1 to 3% of the total annotation gain), leaving `spearfish` 3.1 to 6.9 percentage points ahead of `minimap2` (Section S2). Because the simulated reads are drawn from the same annotation supplied to the mappers, the full-annotation setting inherently favors annotation-guided methods. Two additional tests measure how much of that advantage carries over when transcripts are missing: the 20%-withheld benchmark below and the experimental-read benchmarks in Section 3.4, where the annotated margin is narrower. Withholding 20% of transcripts reduces exact-chain recovery by only 0.3 to 0.8 percentage points for `spearfish` and by 0.3 to 0.6 percentage points for `minimap2` and `bonefish` (while `uLTRA` drops by at most 0.2 percentage points on four datasets and rises by 0.7 on NanoSim cDNA), showing that annotation guidance generalizes beyond the exact transcripts listed in the reference file. In this withheld regime we can also evaluate novel junctions absent from the supplied annotation (Table S7). `spearfish` recovers 83.8 to 94.7% of withheld junctions at 78.5 to 97.4% precision. Relative to `minimap2`, `spearfish` achieves higher novel-junction recall on four of the five datasets (trailing by 1.3 percentage points at 90% ONT accuracy) and higher novel-junction precision on all three PBSIM datasets (by 0.7 to 2.6 percentage points), while on the two NanoSim datasets its precision is 0.1 percentage points above `minimap2` for direct RNA and 0.3 percentage points below for cDNA (see Section 4). On the ONT datasets, `uLTRA` recovers slightly more novel junctions, but 38 to 67% of the novel junctions it reports are false positives.

Simulated mouse datasets show the same pattern (Table S1). Supplementary tables report correct-locus rates (Table S2), junction precision (Table S3), and junction recall (Table S4).

### 3.3 Short exons

Because sparse seeds rarely land inside short exons, short internal exons would appear to be the hardest regime for a sparse-seed mapper. In practice, Table 2 and Figure 3 b show the reverse. Without an annotation on 95% ONT reads, `spearfish` recovers 81.1% of internal exons of 10 to 19 nt and 91.7% of exons of 20 to 29 nt, compared with 17.4% and 75.8% for `minimap2`. `spearfish` achieves this recall because short exons do not rely on whole-genome level-3 seeds at all. When an unanchored exon creates an unexplained gap between flanking anchors, `spearfish` searches that single intron with level-2 cores, splice-site dinucleotide pairs, and short-word scans (Section 2.5). Even for micro-exons shorter than 10 nt, `spearfish` recovers 26.3% without an annotation and 95.6% when annotated exons are available as candidates. In a full component ablation on simulated human reads (Section S2), terminal junction resolution past the outermost anchors (Section 2.6) has the largest aggregate effect (5.3 to 9.4 percentage points of exact intron chains without an annotation, and 7.7 to 14.7 percentage points with one), followed by the positional level-2 core table (2.5 to 6.1 percentage points without an annotation). On 95% ONT reads without an annotation, disabling the AG…GT splice-site scan lowers recall of internal exons shorter than 10 nt by 6.8 percentage points, and disabling the short-word and approximate scan lowers recall of 10 to 19 nt exons by 3.9 percentage points (Table S29).

**Table 2:** Percentage of internal exons recovered with both boundaries exact, binned by exon length, on simulated human ONT reads at 95% accuracy. The final row lists the number of true internal exons in each length bin.

| **Annotation** | **Tool** | **<10 nt** | **10-19 nt** | **20-29 nt** | **30-59 nt** | **≥60 nt** |
|---|---|---|---|---|---|---|
| none | spearfish | 26.3 | 81.1 | 91.7 | 94.3 | 95.0 |
| none | minimap2 | 0.4 | 17.4 | 75.8 | 92.3 | 94.3 |
| none | bonefish | 0.4 | 17.4 | 75.3 | 91.6 | 94.0 |
| full | spearfish | 95.6 | 97.2 | 98.1 | 98.4 | 98.6 |
| full | minimap2 | 45.2 | 93.0 | 96.4 | 97.3 | 97.7 |
| full | bonefish | 28.3 | 82.1 | 92.3 | 96.0 | 97.2 |
| full | uLTRA | 67.9 | 90.7 | 94.1 | 95.6 | 95.7 |
|  | exons | 502 | 3474 | 15087 | 182552 | 2005849 |

### 3.4 Experimental reads

On experimental sequencing data, `spearfish` produces the highest percentage of spliced reads with exclusively annotated junctions across all eleven datasets (Table 3). Without an annotation, `spearfish` exceeds `minimap2` by 0.1 to 4.6 percentage points. With the full annotation, `spearfish` remains ahead on all eleven datasets, by less than 0.1 percentage points on two datasets and by 0.1 to 2.7 percentage points on the remaining nine.

**Table 3:** Percentage of spliced reads whose reported junctions are all annotated across eleven experimental human and mouse datasets, without and with a reference annotation.

| **Reads** | **Annotation** | **spearfish** | **minimap2** | **bonefish** | **uLTRA** |
|---|---|---|---|---|---|
| Human PCR cDNA (UHRR) | none | **88.77** | 87.87 | 87.66 | n/a |
|  | full | **91.42** | 91.13 | 90.56 | 85.19 |
| Human PCR cDNA (LB) | none | **93.30** | 92.19 | 92.05 | n/a |
|  | full | **94.77** | 94.04 | 93.77 | 88.06 |
| Human direct RNA | none | **95.61** | 94.79 | 94.78 | n/a |
|  | full | **97.32** | 97.17 | 97.07 | 94.98 |
| Human PacBio | none | **90.84** | 90.72 | 90.67 | n/a |
|  | full | **91.92** | 91.80 | 91.64 | 90.45 |
| Mouse PCR cDNA, short | none | **95.39** | 93.57 | 93.54 | n/a |
|  | full | **97.06** | 95.52 | 95.44 | 88.51 |
| Mouse cDNA, Q≥10 | none | **94.37** | 92.75 | 92.71 | n/a |
|  | full | **95.65** | 95.27 | 95.15 | 86.66 |
| Mouse direct RNA | none | **94.54** | 89.95 | 89.95 | n/a |
|  | full | **96.67** | 93.99 | 93.61 | 91.58 |
| Mouse direct RNA, Q≥10 | none | **95.57** | 93.46 | 93.45 | n/a |
|  | full | **97.11** | 97.02 | 96.93 | 94.98 |
| Mouse direct RNA, muscle | none | **95.55** | 93.43 | 93.43 | n/a |
|  | full | **97.58** | 97.48 | 96.55 | 95.56 |
| Mouse PacBio | none | **96.02** | 95.79 | 95.79 | n/a |
|  | full | **96.66** | 96.51 | 96.31 | 95.37 |
| Mouse Kinnex FLNC | none | **97.17** | 96.91 | 96.90 | n/a |
|  | full | **97.67** | 97.60 | 97.26 | 97.20 |

Because a mapper could inflate this metric artificially by discarding difficult reads or calling fewer splice junctions per read, we verified the underlying alignment counts (Table S9). Neither artifact occurs. `spearfish` maps more reads and reports more total junctions than `minimap2` on every single dataset. A substantial fraction of reads in several experimental runs remain unmapped by every tool. In the most extreme case, human PCR cDNA (UHRR), 43,354 of the first 100,000 reads map with `spearfish` and 42,919 with `minimap2`. That library contains spike-in RNA whose sequences are absent from the human reference used here. Of the 56,595 reads that neither mapper places, 55,917 align to the spike-in sequences when `minimap2` maps them to the GRCh38 plus spike-in reference of Table S18. The mean number of junctions per spliced read stays within 0.1 of `minimap2` on ten of the eleven datasets. The sole exception is the short mouse PCR cDNA dataset (4.04 vs. 4.23 junctions per spliced read), where `spearfish` reports 37,477 more spliced reads than `minimap2`.

### 3.5 Genes and their processed pseudogenes

Among the eleven experimental human and mouse datasets, the short mouse PCR cDNA run shows the sharpest divergence between mappers. On this dataset, `spearfish` reports 144,787 spliced reads, compared with 107,310 for `minimap2`. For 39,407 reads (22.2% of all reads mapped by both tools), `minimap2` aligns the read as a single unspliced block to a processed pseudogene while `spearfish` maps the same read as spliced to the parent gene.

As described in Section 2.7, a processed pseudogene is an intronless retrotransposed copy of a spliced mRNA that often retains a genomic poly(A) stretch. When a cDNA read retains its own poly(A) tail, a standard base-level aligner can align the entire read, tail included, across the processed pseudogene, whereas at the parent gene there is no genomic sequence for the tail to align against. The resulting extra alignment score biases the aligner toward the pseudogene. If poly(A) tails are indeed driving this disagreement, trimming poly(A) and poly(T) tails from the reads before mapping should shift `minimap2`′s alignments back onto the parent genes.

To test this hypothesis, we trimmed poly(A) and poly(T) tails from the dataset (present on 70.8% of reads) and remapped the trimmed reads. Among the 39,407 disputed reads, `minimap2` then maps 65.2% as spliced reads to the exact parent gene locus originally selected by `spearfish`, leaves 29.4% on the same processed pseudogene, and places 5.4% elsewhere. Its total spliced read count jumps from 107,310 to 136,545. Over the same trimmed reads, `spearfish`’s spliced read count is virtually unchanged (144,787 before trimming vs. 144,854 after), consistent with the locus-selection rule in Section 2.7 preventing tail-induced misplacement without requiring pre-trimming. `bonefish` behaves like `minimap2`. Disabling the processed-pseudogene locus-selection rule (Section 2.7) drops `spearfish`’s spliced read count on the untrimmed mouse PCR cDNA dataset from 144,787 to 84,814, whereas trimming poly(A) tails first raises that no-rule count to 123,433 (Table S30). Poly(A) tails therefore account for roughly two-thirds of the reads redirected from processed pseudogenes to parent genes by the rule, with the remaining third attributable to junction-adjacent alignment losses.

Two caveats qualify this result. First, because experimental reads lack ground truth, tail trimming shows that the mappers converge once tails are removed rather than proving every redirected read originates from the parent gene. `minimap2` retains the pseudogene for 29.4% of the disputed reads even after trimming, and some of those reads may genuinely originate from transcribed pseudogenes. Second, because every read shifted from an unspliced pseudogene to its multi-exon parent gene adds a spliced read with annotated junctions, this rule directly increases the all-annotated metric in Table 3 on this dataset, where `spearfish` shows its largest lead.

### 3.6 Quantification

To assess downstream transcript quantification, we passed each mapper’s alignments to `oarfish` 0.13.0 [3], which projects genomic alignments onto annotated transcripts and estimates isoform abundances, keeping all steps downstream of alignment identical. Each mapper wrote its alignments to a BAM file that `oarfish` then read (commands in Section S8). For `spearfish` these were its default exon-block alignments, with no base-level alignment inside the blocks, and up to four secondary alignments per read. In this mode `oarfish` weighs a read’s candidate transcripts by how well the projected alignment covers each transcript’s exons and does not use the mapper’s alignment score. We measure accuracy using the mean absolute relative difference (MARD) between estimated and true transcript counts, where 0 indicates exact recovery. On all five simulated human datasets, abundances derived from `spearfish` alignments achieve lower MARD than those from `minimap2` and `bonefish`, both with and without an annotation during mapping (Table 4). `uLTRA`, which always uses the annotation, achieves slightly lower MARD than annotated `spearfish` on human HiFi reads and on three of the five mouse datasets, but higher error on the remaining sets (Table S5). Spearman rank correlations confirm this trend. Among the three mappers capable of annotation-free alignment, `spearfish` attains the highest rank correlation in every row for both human (Table S11) and mouse (Table S12). On spike-in transcripts embedded in two experimental human PCR cDNA datasets, all four mappers fall within 0.007 MARD of one another (Table S18).

**Table 4:** Transcript quantification error (MARD between estimated and true read counts; lower is better) produced by `oarfish` from each mapper’s alignments of simulated human reads.

| **Reads** | **Annotation** | **spearfish** | **minimap2** | **bonefish** | **uLTRA** |
|---|---|---|---|---|---|
| ONT, 95% | none | **0.1358** | 0.1439 | 0.1465 | n/a |
|  | full | **0.1318** | 0.1371 | 0.1415 | 0.1345 |
| ONT, 90% | none | **0.1500** | 0.1647 | 0.1730 | n/a |
|  | full | **0.1427** | 0.1508 | 0.1633 | 0.1477 |
| HiFi | none | **0.1381** | 0.1411 | 0.1413 | n/a |
|  | full | 0.1361 | 0.1407 | 0.1410 | **0.1353** |
| NanoSim cDNA | none | **0.3104** | 0.3166 | 0.3170 | n/a |
|  | full | **0.3045** | 0.3140 | 0.3147 | 0.3326 |
| NanoSim dRNA | none | **0.3143** | 0.3171 | 0.3172 | n/a |
|  | full | **0.3092** | 0.3150 | 0.3152 | 0.3096 |

The measures above are computed only over transcripts with simulated reads, so an estimate that assigns reads to unexpressed transcripts is not penalized for doing so. We therefore also scored every estimate over all 644,292 annotated human transcripts (and all annotated mouse transcripts), with a true count of zero wherever no read was simulated. Over all transcripts, `spearfish` again attains the highest Spearman correlation among the three mappers capable of annotation-free alignment in every human and mouse row (Table S13, Table S14). Across 19 of the 20 human and mouse rows, `oarfish` also assigns reads to fewer unexpressed transcripts from `spearfish` alignments than from any competing mapper’s alignments (Table S15, Table S16).

In the simulations above, transcript abundances are drawn from a log-normal distribution, under which 206,943 human transcripts receive reads. Far fewer transcripts are expressed in an experimental sample, where most annotated isoforms of an expressed gene are absent. To test this harder case, we simulated two further human datasets of 500,000 reads each (ONT at 95% accuracy and HiFi) with the transcript abundances that `oarfish` estimated for an SG-NEx H9 cDNA sample [24], so that about 36,000 transcripts receive reads (Table S17). Abundances derived from `spearfish` alignments again have the lowest MARD and the highest Spearman correlations on both datasets, with and without an annotation. `oarfish` also assigns reads to the fewest unexpressed transcripts from `spearfish` alignments on three of the four conditions, trailing `minimap2` slightly on annotated 95% ONT reads (3,290 vs. 3,219). We designed the rule for neighboring annotated sites (Section 2.8) in response to this dataset. Before we added the rule, `oarfish` assigned reads to 3,688 unexpressed transcripts from annotated `spearfish` alignments.

In fact, the intermediate BAM file is unnecessary. Because a `spearfish` alignment consists solely of exon blocks and `oarfish` uses nothing else during projection, we also integrated the `spearfish` spliced mapper into `oarfish` as an in-process backend that passes each read’s blocks directly to projection. On four simulated datasets (human ONT 95%, HiFi, and NanoSim direct RNA, and mouse ONT 90%) the two routes produce the same transcript estimates to within 10^−13^ reads. On the 500,000 simulated human ONT 95% reads, mapping and projection together take 3.3 s in process on 32 threads, compared with 3.6 s to map and write the BAM file and a further 14 s to read and project it. Loading the annotation takes `oarfish` about 22 s on either route, so the total run time falls from 41 s to 33 s. This comparison used a development version of `oarfish` and a `spearfish` commit slightly earlier than the one benchmarked elsewhere in this manuscript, before the BAM-writer speedup measured in Table 10.

### 3.7 Transcript discovery

Because transcript discovery tools group aligned reads by their intron chains and report an isoform when enough reads support a chain, higher exact-chain accuracy during alignment should translate into cleaner transcript models. We tested this using IsoQuant [2] (version 3.10.0) on two simulated human datasets representing current long-read protocols, HiFi and NanoSim cDNA, in the 20%-withheld annotation regime. Both the mapper and IsoQuant were given the same reduced annotation, making every expressed withheld transcript a novel isoform with known ground truth. IsoQuant was run with its protocol-specific presets and `--polya_requirement never` because the simulated reads lack poly(A) tails.

Using `spearfish` alignments, IsoQuant recovers slightly more withheld transcripts than using `minimap2` or `bonefish` alignments (64.7% vs. 64.4% on HiFi reads, and 35.3% vs. 35.2% on NanoSim cDNA reads, Table 5). The larger improvement appears in false novel models, where noisy junction placements create spurious intron chains. IsoQuant reports 367 false novel models from `spearfish` alignments on HiFi reads, compared with 411 from `minimap2` and 423 from `bonefish` (an 11% reduction relative to `minimap2`). On NanoSim cDNA reads, false novel models drop from 287 (`minimap2`) and 286 (`bonefish`) down to 209 (a 27% reduction). Known transcript recall also rises by 0.4 and 0.9 percentage points, respectively.

**Table 5:** Transcript models reconstructed by IsoQuant from each mapper’s alignments of simulated human reads with 20% of transcripts withheld from both the mapper and IsoQuant. Counts cover withheld and known multi-exon transcripts with at least five simulated reads (3,930 withheld and 16,128 known on HiFi; 5,093 withheld and 21,475 known on NanoSim cDNA). Models are evaluated by exact intron-chain match.

| **Reads** | **Measure** | **spearfish** | **minimap2** | **bonefish** |
|---|---|---|---|---|
| HiFi | withheld transcripts found (%) | **64.7** | 64.4 | 64.4 |
|  | novel models that are true (%) | **95.5** | 95.0 | 94.9 |
|  | false novel models | **367** | 411 | 423 |
|  | known transcripts found (%) | **95.3** | 94.9 | 94.8 |
| NanoSim cDNA | withheld transcripts found (%) | **35.3** | 35.2 | 35.2 |
|  | novel models that are true (%) | **93.0** | 90.6 | 90.6 |
|  | false novel models | **209** | 287 | 286 |
|  | known transcripts found (%) | **75.4** | 74.5 | 74.5 |

To test isoform discovery on experimental reads with known structures, we evaluated the 60 spliced SIRV spike-in transcripts present in two experimental human PCR cDNA datasets after removing all SIRV annotations from the reference given to both the mapper and IsoQuant. Across all three mappers, IsoQuant recovers 31 SIRV isoforms in one dataset and 32 in the other, while producing one fewer unmatched model on the spike-in contig from `spearfish` alignments in each dataset (Table S27).

Because IsoQuant discards reads that disagree with the annotation (including reads from novel isoforms) whenever their mapping quality falls below 5, well-calibrated mapping qualities are essential for transcript discovery (Section 2.7, Section 3.8).

### 3.8 Mapping quality and reads from outside the genome

An informative mapping quality separates correctly placed reads from misplaced ones when downstream tools filter on a threshold. Across all fifteen simulated human, mouse, and fly datasets mapped without an annotation, `spearfish` places more reads at their true locus than `minimap2` on every dataset (Table S34). At a threshold of 10, `spearfish` retains 97.2% of all reads at their true locus with 1,293 misplaced reads in total, compared with 96.9% and 1,555 for `minimap2`. At a threshold of 30, `spearfish` retains 93.7% with 278 misplaced reads, compared with 96.0% and 587 for `minimap2`. The fitted scale is therefore more conservative than `minimap2`′s, passing roughly half as many misplaced reads at a strict threshold while retaining slightly fewer correctly placed reads. Individual datasets vary around this overall trend. At a threshold of 10, `minimap2` retains more true-locus reads on eight of the fifteen datasets (including all six PBSIM ONT sets) and passes fewer misplaced reads on six, and on fly HiFi reads `minimap2` passes zero misplaced reads at 30 compared with 10 for `spearfish`. Because twelve of the fifteen datasets were used to fit the logistic models (Section S5), those rows reflect in-sample performance. On the three held-out datasets (marked in Table S34), the same tradeoff holds, with `spearfish` passing 335 misplaced reads at threshold 10 and 96 at 30 (vs. 436 and 206 for `minimap2`) while retaining 93.9% of true-locus reads at 30 (vs. 96.3% for `minimap2`).

Because the simulated benchmarks contain only reads with a true genomic origin, they do not test how each mapper handles reads that do not originate from the reference. We therefore mapped seven non-reference datasets of 100,000 reads each to the human genome (Table 6): reads emitted as unalignable by Trans-NanoSim, experimental human reads reversed without complementing, random nucleotide sequences, and simulated *D. melanogaster* reads (which share genuine homology with human at conserved genes). Across the six sets without homology, `spearfish` reports 0 to 23 alignments per 100,000 reads and assigns mapping quality 5 or higher to at most 9, fewer than `minimap2` and `bonefish` on reversed ONT reads (19 or 20). All three tools report at most 1 alignment per 100,000 reads on random sequences and unalignable NanoSim reads. On reversed ONT reads, `spearfish` reports fewer alignments than `minimap2` and `bonefish` (16 to 23 vs. 83 to 87). Only on reversed PacBio reads does `spearfish` report more alignments than `minimap2` and `bonefish` (13 vs. 6, with 4 at mapping quality 5 or higher). Simple-sequence repeats such as (GAA)_n_, (CA)_n_, and (GATA)_n_ remain simple repeats when reversed, so a reversed read containing one still matches genomic copies of the same motif. Before we added the filter for weak partial hits in simple repeats (Section 2.7), `spearfish` reported 79 alignments on the reversed PacBio set. All 79 lay in such repeats, and about a third came from a single abundant transcript whose coding sequence contains a glutamate-rich repeat. They covered a median of 5% of the read, most rested on one or two seed matches, and 66 scored under 0.8 per aligned read base. With that filter, reversed PacBio alignments drop from 79 to 13 while 0.002% of alignments are removed across the benchmark read sets.

**Table 6:** Non-reference reads mapped to the human genome without an annotation: alignments reported per 100,000 reads by `spearfish` (sf), `minimap2` (mm2), and `bonefish` (bf), in total and with mapping quality (Q) at least 5 and at least 30. Reversed reads are experimental human reads reversed without complementing, preserving read length and nucleotide composition while destroying sequence homology.

| **Reads** | **All: sf** | **mm2** | **bf** | **Q≥5: sf** | **mm2** | **bf** | **Q≥30: sf** | **mm2** | **bf** |
|---|---|---|---|---|---|---|---|---|---|
| NanoSim unaligned, cDNA | 1 | 0 | 0 | 0 | 0 | 0 | 0 | 0 | 0 |
| NanoSim unaligned, dRNA | 0 | 0 | 0 | 0 | 0 | 0 | 0 | 0 | 0 |
| Reversed PCR cDNA | 23 | 86 | 87 | 9 | 20 | 20 | 0 | 3 | 3 |
| Reversed direct RNA | 16 | 83 | 83 | 8 | 19 | 19 | 0 | 5 | 5 |
| Reversed PacBio | 13 | 6 | 6 | 4 | 0 | 0 | 1 | 0 | 0 |
| Random bases | 0 | 0 | 0 | 0 | 0 | 0 | 0 | 0 | 0 |
| Fly reads (ONT, 95%) | 1837 | 776 | 764 | 1196 | 426 | 412 | 245 | 145 | 104 |

Cross-species mapping of *D. melanogaster* reads to the human genome yields 1,837 alignments per 100,000 reads for `spearfish` vs. 776 for `minimap2` (2.4 times as many). Nearly all of these alignments (95%) overlap human coding sequence, with short aligned segments (median 313 bases) at a median identity of 76% (at least 60% for 99% of alignments). The 1,169 alignments reported only by `spearfish` span shorter conserved segments (median 268 bases), and `spearfish` assigns mapping quality 30 or higher to 245 of its 1,837 alignments (`minimap2`: 145 of 776).

### 3.9 Generalization to an unseen species

All fixed constants in `spearfish` (Section S7) were originally chosen while developing on human and mouse datasets, creating a risk of overfitting to mammalian gene structure. To test generalization on an unseen genome, we simulated 500,000 reads per error model from *Drosophila melanogaster* (BDGP6.54, Ensembl release 115) and ran all four mappers with the same settings.

Our initial run exposed two failure modes rooted in mammalian assumptions. First, without an annotation, `spearfish` initially recovered exact intron chains for only 60.7 to 69.8% of fly reads, far behind `minimap2` (83.8 to 95.4%). At that stage, `spearfish` converted every genomic skip shorter than 60 bases into an exon deletion, which matches mammalian biology where skips under 60 bases are almost always deletions. In *D. melanogaster*, however, one-sixth of all introns are shorter than 60 bases, and every one of them was discarded. On longer introns, `spearfish` already surpassed `minimap2` across every length class (95% ONT reads). We therefore revised the short-skip rule (Section 2.3) so that skips of 40 to 59 bases are reported as introns whenever they are annotated, or whenever they carry GT-AG or GC-AG splice dinucleotides and the genome is either unannotated or annotated with at least 1% of introns below 60 bases.

Second, even after short introns were restored, annotation-free `spearfish` still trailed `minimap2` on fly HiFi reads by 0.9 percentage points and on 95% ONT reads by 0.4 percentage points. Inspection traced those errors to reads from repeat families with more than 64 genomic copies. Two earlier rules failed on such reads. First, the hard 64-occurrence cap stripped more cores from the strand carrying more copies of the repeat family, pushing reads onto the opposite strand. Second, summing weights over all anchors in a locus let multi-copy tandem arrays outscore the single true copy. We introduced the adaptive 256-occurrence cap and per-core weight deduplication described in Section 2.3, and raised the locus retention threshold from 0.25 to 0.4 of the top locus weight to offset the additional weak loci retained under deduplicated weights.

Table 7 and all other benchmarks in this manuscript use the updated mapper. Across the two mapper versions bracketing these changes, simulated exact-chain recovery shifted by −0.01 to +0.02 percentage points on human and rose by 0.09 to 0.17 percentage points on mouse, while concordance on experimental reads changed by −0.01 to −0.05 percentage points without an annotation and rose by 0.01 to 0.14 percentage points with one. Because these two rules were modified after inspecting fly results, fly serves as a validation test only for all other constants, which remained untouched.

**Table 7:** Percentage of simulated *Drosophila melanogaster* reads with an exact intron chain, formatted as in Table 1.

| **Reads** | **Annotation** | **spearfish** | **minimap2** | **bonefish** | **uLTRA** |
|---|---|---|---|---|---|
| ONT, 95% | none | **91.07** | 90.05 | 90.03 | n/a |
|  | full | **96.34** | 94.42 | 94.33 | 92.43 |
|  | a fifth withheld | **95.64** | 93.86 | 93.78 | 92.22 |
| ONT, 90% | none | **85.15** | 83.80 | 83.74 | n/a |
|  | full | **94.97** | 92.35 | 92.16 | 87.88 |
|  | a fifth withheld | **93.75** | 91.61 | 91.41 | 87.51 |
| HiFi | none | **96.01** | 95.44 | 95.44 | n/a |
|  | full | **97.57** | 95.95 | 95.85 | 96.32 |
|  | a fifth withheld | **97.33** | 95.80 | 95.70 | 96.23 |
| NanoSim cDNA | none | **92.24** | 89.27 | 89.26 | n/a |
|  | full | **95.22** | 90.87 | 90.83 | 91.46 |
|  | a fifth withheld | **94.80** | 90.52 | 90.48 | 91.38 |
| NanoSim dRNA | none | **92.26** | 91.02 | 91.02 | n/a |
|  | full | **96.05** | 92.83 | 92.81 | 92.25 |
|  | a fifth withheld | **95.57** | 92.53 | 92.51 | 92.17 |

With these updates, `spearfish` leads all competing mappers on *D. melanogaster* exact intron chains across all five datasets, by 0.6 to 3.0 percentage points without an annotation and by 1.3 to 3.8 percentage points over the best competitor with one (1.6 to 4.4 percentage points over `minimap2`, with `uLTRA` as runner-up on two datasets) (Table 7). In an earlier version of `spearfish`, one narrow gap remained. On the three annotation-free PBSIM sets, it placed 0.04 to 0.09 percentage points fewer reads at the true locus than `minimap2` because several repeat families contain more near-identical copies than the mapper then evaluated per read. Evaluating more candidate chains per read and pre-ranking tied copies by matching read bases (Section 2.7) closed that gap, and `spearfish` now places 0.2 to 2.4 percentage points more reads at the true locus than `minimap2` across all five annotation-free fly datasets (Table S19). For quantification, `spearfish` achieves lower MARD than `minimap2` and `bonefish` on all five fly datasets (both with and without an annotation), while `uLTRA` achieves the lowest MARD overall by a clear margin (0.111 vs. 0.125 for annotated `spearfish` on 95% ONT reads) (Table S22).

### 3.10 A fourth species, first run on a frozen mapper

Because two rules were revised after the initial *D. melanogaster* run, fly is only a partial test of generalization. For a stricter test, we froze `spearfish` and ran a single benchmark on zebrafish (*Danio rerio*, GRCz11 with Ensembl release 115), having mapped no zebrafish reads beforehand. The 1.37 Gbp zebrafish genome retains numerous gene pairs from the teleost whole-genome duplication, so reads frequently match closely related paralogs. Alongside the same five simulated read profiles used for the other species, we mapped 100,000 experimental PacBio Iso-Seq reads from adult liver (Table S38). Because no public zebrafish ONT RNA datasets from current chemistries were available, the experimental evaluation is limited to PacBio reads.

One subsequent rule refinement drew on these zebrafish results. When we first introduced the motif-cost rule for neighboring annotated sites (Section 2.8), designed on human reads, exact intron-chain recovery on the two annotated zebrafish ONT datasets fell by up to 0.19 percentage points. We therefore restricted that rule to sites with an annotated neighbor and exempted read ends. All results below come from the final mapper, matching the rest of this manuscript, and every value in Table 8 lies within 0.02 percentage points of the original frozen run (with annotation-free rows unaffected by any zebrafish-informed change).

**Table 8:** Percentage of simulated zebrafish (*Danio rerio*) reads with an exact intron chain, formatted as in Table 1.

| **Reads** | **Annotation** | **spearfish** | **minimap2** | **bonefish** | **uLTRA** |
|---|---|---|---|---|---|
| ONT, 95% | none | **81.03** | 79.01 | 78.78 | n/a |
|  | full | **92.95** | 88.29 | 87.63 | 86.96 |
|  | a fifth withheld | **90.77** | 86.91 | 86.29 | 85.77 |
| ONT, 90% | none | **71.07** | 68.12 | 67.62 | n/a |
|  | full | **90.84** | 83.90 | 82.36 | 79.37 |
|  | a fifth withheld | **87.58** | 82.03 | 80.59 | 77.72 |
| HiFi | none | **89.70** | 89.68 | 89.60 | n/a |
|  | full | **94.77** | 92.24 | 91.94 | 93.73 |
|  | a fifth withheld | **93.70** | 91.69 | 91.42 | 92.89 |
| NanoSim cDNA | none | **83.60** | 80.33 | 80.20 | n/a |
|  | full | **91.45** | 84.30 | 84.04 | 85.03 |
|  | a fifth withheld | **89.81** | 83.50 | 83.25 | 84.50 |
| NanoSim dRNA | none | **83.54** | 82.01 | 81.95 | n/a |
|  | full | **93.25** | 86.72 | 86.57 | 85.49 |
|  | a fifth withheld | **91.35** | 85.91 | 85.76 | 85.02 |

On simulated zebrafish reads, `spearfish` recovers the highest percentage of exact intron chains in all fifteen rows of Table 8, reproducing the pattern seen in human, mouse, and fly. Without an annotation, it leads `minimap2` by 1.5 to 3.3 percentage points across the four ONT datasets and by 0.02 percentage points on HiFi reads. With the full annotation, it leads the best competitor by 1.0 to 6.9 percentage points, and with 20% of transcripts withheld by 0.8 to 5.6 percentage points. Without an annotation, `spearfish` also places 0.3 to 2.4 percentage points more reads at the true locus than `minimap2` (Table S23). Competing mappers lead in two secondary comparisons. `uLTRA` places 0.05 to 0.53 percentage points more reads at the true locus than `spearfish` in six of the ten annotated rows, and on annotation-free HiFi reads `minimap2` achieves 0.19 percentage points higher junction precision and 0.28 percentage points higher junction recall (Table S24, Table S25) while recovering nearly the same fraction of exact intron chains.

On the experimental PacBio liver reads mapped without an annotation, every reported junction is annotated for 94.54% of spliced reads mapped by `spearfish`, compared with 92.88% for `minimap2` (Table S26). With 20% of transcripts withheld, 88.0% of the unannotated junctions reported by `spearfish` match junctions in the withheld transcripts, compared with 86.4% for `minimap2` and 83.1% for `uLTRA`.

### 3.11 Speed and memory

Table 9 compares runtime and peak memory on two simulated and two experimental human datasets (with single-threaded simulated times plotted in Figure 3 c). On a single thread, `spearfish` maps 100,000 simulated 95% ONT reads in 15.8 s (0.16 ms per read) and 100,000 HiFi reads in 7.9 s (0.08 ms per read), using 41 and 83 times less CPU time than `minimap2` and 6.9 and 12 times less than `bonefish`. On experimental datasets the speedup remains large, though narrower (we have not isolated the specific cause). `spearfish` takes 0.15 ms per PCR cDNA read (11 times less CPU time than `minimap2` and 3.7 times less than `bonefish`) and 0.31 ms per PacBio read (23 times and 5.1 times less, respectively). With 32 threads, `spearfish` maps each dataset in 0.4 to 1.2 s of wall time. Because index loading dominates the 10 to 34 s wall times of `minimap2` and `bonefish` on datasets of this size at 32 threads, single-threaded CPU time provides the cleaner measure of per-read mapping speed. All timings measure end-to-end process runtime, including index loading. The headline speedups compare exon-block output from `spearfish` against base-level output from `minimap2` and `bonefish`, neither of which provides an exon-block mode. Enabling base-level alignment in `spearfish` increases its CPU time by 5 to 23% (Table 10) and reduces the speedup ratios proportionally. Annotation-guided runs and `uLTRA` were not timed. Enabling `--sensitive` (Section 2.7) uses 8 to 9% more CPU time than the default mode on the two simulated datasets and 32 to 33% more on the two experimental datasets, where more reads are weakly seeded. Across all fifteen simulated human, mouse, and fly datasets, it adds 0.00 to 0.12 percentage points to both exact intron-chain recovery and true-locus placement, with the largest gains on fly and at 90% ONT accuracy (Table S35). Peak memory for `spearfish` ranges from 5.5 to 7.9 GB (dominated by the shared genome index), compared with 14 to 25 GB for `minimap2` and `bonefish`.

**Table 9:** Wall time, CPU time, and peak memory for annotation-free human read mapping (median of three runs), emitting exon blocks (`spearfish`) or base-level PAF alignments (`minimap2`, `bonefish`). The simulated sets and the PacBio set contain 100,000 reads each, and the PCR cDNA (LB) set contains 59,694 reads.

| **Reads** | **Threads** | **Tool** | **Wall (s)** | **CPU (s)** | **Peak (GB)** |
|---|---|---|---|---|---|
| Simulated ONT, 95% | 1 | spearfish | 15.9 | 15.8 | 6.6 |
| Simulated ONT, 95% | 1 | minimap2 | 648.1 | 647.2 | 14.6 |
| Simulated ONT, 95% | 1 | bonefish | 108.4 | 109.7 | 13.7 |
| Simulated ONT, 95% | 32 | spearfish | 0.7 | 16.7 | 6.8 |
| Simulated ONT, 95% | 32 | minimap2 | 31.2 | 708.7 | 23.8 |
| Simulated ONT, 95% | 32 | bonefish | 14.2 | 121.9 | 16.0 |
| Simulated HiFi | 1 | spearfish | 7.9 | 7.9 | 5.5 |
| Simulated HiFi | 1 | minimap2 | 655.9 | 655.0 | 14.9 |
| Simulated HiFi | 1 | bonefish | 94.8 | 96.2 | 13.8 |
| Simulated HiFi | 32 | spearfish | 0.4 | 8.5 | 5.7 |
| Simulated HiFi | 32 | minimap2 | 31.3 | 716.5 | 24.9 |
| Simulated HiFi | 32 | bonefish | 13.5 | 107.8 | 16.0 |
| PCR cDNA (LB) | 1 | spearfish | 8.7 | 8.7 | 7.5 |
| PCR cDNA (LB) | 1 | minimap2 | 94.8 | 94.6 | 14.1 |
| PCR cDNA (LB) | 1 | bonefish | 30.8 | 32.2 | 13.6 |
| PCR cDNA (LB) | 32 | spearfish | 0.4 | 9.2 | 7.7 |
| PCR cDNA (LB) | 32 | minimap2 | 12.1 | 98.7 | 17.4 |
| PCR cDNA (LB) | 32 | bonefish | 10.4 | 35.2 | 14.3 |
| PacBio | 1 | spearfish | 31.0 | 30.9 | 7.7 |
| PacBio | 1 | minimap2 | 726.0 | 725.0 | 14.1 |
| PacBio | 1 | bonefish | 157.0 | 158.6 | 14.0 |
| PacBio | 32 | spearfish | 1.2 | 33.3 | 7.9 |
| PacBio | 32 | minimap2 | 33.5 | 769.9 | 24.0 |
| PacBio | 32 | bonefish | 14.7 | 169.9 | 17.1 |

Although exon-block output suffices for quantification and most assemblers, requesting full base-level alignment within every exon block increases single-threaded CPU time by only 5 to 23%, and writing compressed BAM instead of PAF adds 3 to 5% (Table 10). Section S10 compares the resulting base-level edit rates and indel counts directly with `minimap2`. Building the 9.5 GB human genome index takes 25 s of wall time on 32 threads with 12.1 GB peak memory, requiring less memory than either `minimap2` or `bonefish` (Table S6).

**Table 10:** Single-threaded CPU time (s) for `spearfish` across output modes on the datasets of Table 9, with percentage overhead relative to exon-block PAF output.

| **Reads** | **Exon blocks, PAF** | **Base level, PAF** | **Exon blocks, BAM** |
|---|---|---|---|
| Simulated ONT, 95% | 15.8 | 19.5 (+23%) | 16.3 (+3%) |
| Simulated HiFi | 7.9 | 9.0 (+14%) | 8.3 (+5%) |
| PCR cDNA (LB) | 8.7 | 9.2 (+6%) | 9.0 (+3%) |
| PacBio | 30.9 | 32.4 (+5%) | 32.4 (+5%) |

### 3.12 Where the computation goes

The design of `spearfish` rests on the premise that most of a read requires no base-level alignment. Internal counters measure how often the fast paths apply (Table 11). The percentage of inter-anchor junctions placed solely by exact extension, bypassing dynamic programming altogether, tracks read accuracy: 74.2% on simulated HiFi reads, 41.3 to 49.7% on simulated reads near 95% accuracy, 20.2% at 90% accuracy, and 55.8 to 79.3% across the four experimental human datasets. Similarly, `spearfish` computes base-level exon alignments for 10.7 to 33.1% of mapped simulated reads and 12.1 to 51.0% of mapped experimental reads. The remaining reads are reported directly from anchors and locally placed junctions. Exon-block scoring triggers most frequently where reads have competing loci or sparsely anchored hits, especially on simulated reads at 90% ONT accuracy and on experimental reads, peaking on the two PCR cDNA datasets where poly(A) tails generate competing processed-pseudogene alignments (Section 3.5). Because the mapper’s internal counters do not instrument every auxiliary dynamic-programming table, we do not report total dynamic-programming cell counts per read.

**Table 11:** Internal workload statistics for annotation-free mapping of human reads with `spearfish`. Junctions placed by exact extension require no dynamic programming. Base-level exon-block alignment runs only when multiple loci compete for a read or a lone hit has few anchors (Section 2.7). Junction counts include all inter-anchor junctions across built chains and exclude terminal junctions at read ends.

| **Reads** | **Junctions placed by exact extension (%)** | **Mapped reads with exon blocks aligned (%)** |
|---|---|---|
| ONT, 95% | 43.0 | 20.8 |
| ONT, 90% | 20.2 | 33.1 |
| HiFi | 74.2 | 10.7 |
| NanoSim cDNA | 49.7 | 25.3 |
| NanoSim dRNA | 41.3 | 23.5 |
| Human PCR cDNA (UHRR) | 55.8 | 39.9 |
| Human PCR cDNA (LB) | 62.5 | 51.0 |
| Human direct RNA | 59.0 | 33.2 |
| Human PacBio | 79.3 | 12.1 |

## 4 Discussion

Our results show that a spliced mapper can match or exceed full base-level aligners without aligning exon interiors for most reads. Depending on read accuracy, `spearfish` runs base-level exon alignment on 11 to 33% of mapped simulated reads and 12 to 51% of mapped experimental reads, and places 20 to 79% of inter-anchor junctions by exact extension without dynamic programming (Table 11). Once sparse LCP anchors position the bulk of each exon, `spearfish` restricts sequence comparison to splice boundaries, unanchored short exons, read ends, and competing loci, escalating search effort only on noisy reads or poorly fitting junctions.

On simulated reads, supplying a reference annotation improves accuracy more for `spearfish` than for competing aligners because `spearfish` introduces annotated introns as explicit search candidates wherever sequence evidence is sparse, especially at unanchored read ends (turning an unseeded 12-base terminal exon into one of a few candidates tested against the read), whereas aligners that apply only scoring bonuses can promote a known splice site only if their dynamic program already explores that path. In our ablation (Section S2), using annotated junctions as search candidates accounts for nearly all of this gain; adding annotated exon intervals accounts for only 1 to 3%, concentrated on micro-exons (Table 2). Because simulated reads are drawn from the supplied annotation and the annotated lead over `minimap2` on experimental reads is modest (below 0.2 percentage points on six of eleven datasets, Section 3.4), the full simulated margin is unlikely to carry over to experimental data.

In three benchmark regimes, `minimap2` outperforms `spearfish`. First, for novel junctions absent from a reduced annotation, `minimap2` achieves higher precision on three of the four NanoSim datasets (by 0.3 to 1.2 percentage points) and 1.3 percentage points higher recall at 90% ONT accuracy on human (Table S7, Table S8), whereas `spearfish` leads in novel-junction precision on all three PBSIM datasets. Second, `minimap2` assigns mapping quality 30 or higher to more correctly placed simulated reads (96.0% vs. 93.7%) and reports fewer spurious alignments on reversed PacBio reads (6 vs. 13 per 100,000 reads), although `spearfish` matches `minimap2` on random and unalignable NanoSim reads and reports fewer alignments on reversed ONT reads (Section 3.8). Third, when both mappers align an annotated experimental read as spliced to the same locus (965,303 reads across eleven datasets, 11,908 pairs of differing overlapping introns; Table S10), `minimap2` more often selects the annotated intron (2,161 pairs where only `minimap2`′s intron is annotated vs. 924 for `spearfish`, larger on 9 of eleven datasets). In 91% of those `minimap2`-annotated pairs, `spearfish`’s unannotated intron has a canonical motif, and the read has fewer edits against `spearfish`’s alignment in 75% of pairs vs. 24% for `minimap2`. From the read sequence alone, one cannot determine which intron is biologically correct, though on simulated reads roughly half of unannotated junctions within 10 bases of an annotated intron are false positives (Section 2.8).

Several limitations apply to the current implementation and evaluation. The spliced genome mode is designed for long reads and is untested on short-read RNA-seq. Because each alignment is a single colinear chain at one locus, `spearfish` does not detect chimeric fusion transcripts or back-spliced circular RNAs. Non-canonical junctions are excluded at read ends and accepted internally only under strong sequence support, so organisms with atypical splicing would require different site penalties; introns longer than 200,000 bases require raising the maximum intron limit. All scoring constants were tuned on the human and mouse datasets reported here, with no held-out datasets from either species, whereas competing mappers ran at their published defaults without tuned bonuses or two-pass modes. Likewise, the mapping-quality model was fitted on twelve of the fifteen simulated rows in Table S34, and the unannotated-site penalty and read-end margins were informed by the withheld-transcript benchmarks. Evaluations that followed initial tuning are the poly(A)-tailed sets (aside from the tail-truncation rule added for them, Section S3), *D. melanogaster* (aside from two revised rules, Section 3.9), and zebrafish (first evaluated on a frozen mapper before restricting the neighboring-site rule, Section 3.10); more distant genomes could expose further edge cases. Finally, downstream isoform discovery tested one assembler (IsoQuant) on two simulated profiles and two spike-in sets using a single replicate (Section 3.7), and downstream quantification differences are small (0.003 to 0.015 MARD) without replicate variance estimates.

Three extensions fit naturally within this architecture. First, because `spearfish` uses known junctions at mapping time rather than during indexing, high-confidence junctions from a fast first pass could guide a second pass, mirroring two-pass splice discovery workflows [14] and bringing much of the annotation-guided gain to poorly annotated genomes. Second, because `spearfish` already partitions sparse LCP anchors into candidate loci on both strands (Section 2.3), extending chaining to pair complementary non-colinear chains when a long segment of a read remains unanchored by the primary chain would enable detection of chimeric fusion transcripts and back-spliced circular RNAs with little overhead on ordinary colinear reads. Third, just as our in-process `oarfish` backend passes exon blocks directly to transcript quantification (Section 3.6), exposing exon-block alignments and mapping qualities in process to transcript discovery tools could eliminate BAM serialization and parsing overhead from isoform assembly as well.

## Code and data availability

`spearfish` is available at https://github.com/COMBINE-lab/spearfish. Scripts to reproduce the benchmarks, tables, and figures, along with relevant software versions, are available at https://github.com/COMBINE-lab/spearfish-splice-paper-scripts. Public accessions for all experimental read datasets are listed in Section S9.

## Acknowledgements

This work was supported by the US National Institutes of Health (R01HG009937) and by grants 2022-311195 and 2024-342821 from the Chan Zuckerberg Initiative DAF, an advised fund of the Chan Zuckerberg Initiative Foundation. This work was supported in part by complimentary access to Google Antigravity and Gemini 4 Argon to accelerate scientific workflows.

## Disclosures

RP is a co-founder of Ocean Genomics Inc. Anthropic’s Opus and Fable models and Google’s Gemini Neon and Carbon models were used in implementing the spliced mapping capabilities of `spearfish` described herein and during the drafting and refinement of this manuscript.

## Notes

https://github.com/COMBINE-lab/spearfish

## Bibliography

1. Chen Y, Sim A, Wan YK, et al (2023) Context-aware transcript quantification from long-read RNA-seq data with Bambu. Nature Methods 20:1187–1195. 10.1038/s41592-023-01908-w

2. Prjibelski AD, Mikheenko A, Joglekar A, et al (2023) Accurate isoform discovery with IsoQuant using long reads. Nature Biotechnology 41:915–918. 10.1038/s41587-022-01565-y

3. Jousheghani ZZ, Singh NP, Patro R (2025) Oarfish: Enhanced probabilistic modeling leads to improved accuracy in long read transcriptome quantification. Bioinformatics 41:i304–i313. 10.1093/bioinformatics/btaf240

4. Li H (2018) Minimap2: pairwise alignment for nucleotide sequences. Bioinformatics 34:3094–3100. 10.1093/bioinformatics/bty191

5. Li H (2021) New strategies to improve minimap2 alignment accuracy. Bioinformatics 37:4572–4574. 10.1093/bioinformatics/btab705

6. Kalikar S, Jain C, Vasimuddin M, Misra S (2022) Accelerating minimap2 for long-read sequencing applications on modern CPUs. Nature Computational Science 2:78–83. 10.1038/s 43588-022-00201-8

7. Sadasivan H, Maric M, Dawson E, et al (2023) Accelerating Minimap2 for accurate long read alignment on GPUs. Journal of Biotechnology and Biomedicine 6:13–23. 10.26502/jbb.2642-91280067

8. Costo D (2026) bonefish: a fast aligner for Oxford Nanopore and PacBio HiFi reads. https://github.com/DylanCosto/bonefish

9. Wang JR, Li H (2026) Memory-safe high-performance sequence mapping with rammap. bioRxiv. 10.64898/2026.05.26.726289

10. Wu TD, Watanabe CK (2005) GMAP: a genomic mapping and alignment program for mRNA and EST sequences. Bioinformatics 21:1859–1875. 10.1093/bioinformatics/bti310

11. Dobin A, Davis CA, Schlesinger F, et al (2013) STAR: ultrafast universal RNA-seq aligner. Bioinformatics 29:15–21. 10.1093/bioinformatics/bts635

12. Liu B, Liu Y, Li J, et al (2019) deSALT: fast and accurate long transcriptomic read alignment with de Bruijn graph-based index. Genome Biology 20:274. 10.1186/s13059-019-1895-9

13. Sahlin K, Mäkinen V (2021) Accurate spliced alignment of long RNA sequencing reads. Bioinformatics 37:4643–4651. 10.1093/bioinformatics/btab540

14. Parker MT, Knop K, Barton GJ, Simpson GG (2021) 2passtools: two-pass alignment using machine-learning-filtered splice junctions increases the accuracy of intron detection in long-read RNA sequencing. Genome Biology 22:72. 10.1186/s13059-021-02296-0

15. Abdelgawad H, Martayan I, Marchet C, Patro R (2026) spearfish: ultrafast Δ-mapping of long reads to redundant transcriptomes. bioRxiv. 10.64898/2026.11.05.764698

16. Sahinalp SC, Vishkin U (1996) Efficient approximate and dynamic matching of patterns using a labeling paradigm. In: Proceedings of the 37th Annual Symposium on Foundations of Computer Science (FOCS). pp 320–328

17. BilkentCompGen (2026) lcptools: locally consistent parsing for sequence analysis. https://github.com/BilkentCompGen/lcptools

18. Burset M, Seledtsov IA, Solovyev VV (2000) Analysis of canonical and non-canonical splice sites in mammalian genomes. Nucleic Acids Research 28:4364–4375. 10.1093/nar/28.21.4364

19. Myers G (1999) A fast bit-vector algorithm for approximate string matching based on dynamic programming. Journal of the ACM 46:395–415. 10.1145/316542.316550

20. Marco-Sola S, Moure JC, Moreto M, Espinosa A (2021) Fast gap-affine pairwise alignment using the wavefront algorithm. Bioinformatics 37:456–463. 10.1093/bioinformatics/btaa777

21. Mudge JM, Carbonell-Sala S, Diekhans M, et al (2025) GENCODE 2025: reference gene annotation for human and mouse. Nucleic Acids Research 53:D966–D975. 10.1093/nar/gkae1078

22. Ono Y, Hamada M, Asai K (2022) PBSIM3: a simulator for all types of PacBio and ONT long reads. NAR Genomics and Bioinformatics 4:lqac092. 10.1093/nargab/lqac092

23. Hafezqorani S, Yang C, Lo T, et al (2020) Trans-NanoSim characterizes and simulates nanopore RNA-sequencing data. GigaScience 9:giaa061. 10.1093/gigascience/giaa061

24. Chen Y, Davidson NM, Wan YK, et al (2025) A systematic benchmark of Nanopore long-read RNA sequencing for transcript-level analysis in human cell lines. Nature Methods 22:801–812. 10.1038/s41592-025-02623-4

