## Supplementary Information for "Sparse anchoring and local junction resolution enable rapid and accurate spliced mapping of long-read RNA-seq in spearfish"


Rob Patro[1,*]

[1]Department of Computer Science and UMIACS, University of Maryland, College Park, MD, USA
[*]Corresponding author: rob@cs.umd.edu


#### S1 Further results

Table S1: Percentage of simulated mouse reads with an exact intron chain.

| Reads | Annotation | spearfish | minimap2 | bonefish | uLTRA |
|---|---|---|---|---|---|
| ONT, 95% | none | **85.92** | 83.83 | 83.67 | n/a |
| | full | **94.38** | 90.61 | 90.06 | 87.57 |
| | a fifth withheld | **93.68** | 89.88 | 89.34 | 87.37 |
| ONT, 90% | none | **75.70** | 73.05 | 72.61 | n/a |
| | full | **90.69** | 85.30 | 83.84 | 78.80 |
| | a fifth withheld | **89.72** | 84.67 | 83.21 | 78.53 |
| HiFi | none | **94.70** | 93.84 | 93.81 | n/a |
| | full | **97.65** | 94.66 | 94.60 | 95.41 |
| | a fifth withheld | **97.28** | 94.24 | 94.18 | 95.21 |
| NanoSim cDNA | none | **88.12** | 84.29 | 84.22 | n/a |
| | full | **93.72** | 86.94 | 86.75 | 84.66 |
| | a fifth withheld | **93.15** | 86.34 | 86.15 | 85.12 |
| NanoSim dRNA | none | **87.78** | 85.95 | 85.95 | n/a |
| | full | **94.82** | 89.22 | 89.14 | 87.74 |
| | a fifth withheld | **94.22** | 88.71 | 88.63 | 87.68 |

Table S2: Percentage of simulated human reads placed at the true genomic locus.

| Reads | Annotation | spearfish | minimap2 | bonefish | uLTRA |
|---|---|---|---|---|---|
| ONT, 95% | none | **99.01** | 98.81 | 98.80 | n/a |
| | full | 99.09 | 98.82 | 98.82 | **99.32** |
| | a fifth withheld | 99.05 | 98.82 | 98.81 | **99.30** |
| ONT, 90% | none | **98.64** | 98.50 | 98.48 | n/a |
| | full | 98.74 | 98.52 | 98.50 | **99.16** |
| | a fifth withheld | 98.69 | 98.52 | 98.49 | **99.13** |
| HiFi | none | **99.24** | 99.07 | 99.07 | n/a |
| | full | 99.31 | 99.08 | 99.08 | **99.41** |
| | a fifth withheld | 99.30 | 99.08 | 99.08 | **99.40** |
| NanoSim cDNA | none | **98.52** | 96.20 | 96.20 | n/a |
| | full | **98.62** | 96.21 | 96.21 | 97.49 |
| | a fifth withheld | **98.60** | 96.21 | 96.21 | 97.44 |
| NanoSim dRNA | none | **99.10** | 98.35 | 98.35 | n/a |
| | full | 99.19 | 98.36 | 98.36 | **99.21** |
| | a fifth withheld | 99.16 | 98.35 | 98.35 | **99.18** |

Table S3: Junction precision (%) on simulated human reads: percentage of reported junctions that match a true junction of the read exactly.

| Reads | Annotation | spearfish | minimap2 | bonefish | uLTRA |
|---|---|---|---|---|---|
| ONT, 95% | none | **97.60** | 97.46 | 97.36 | n/a |
| | full | **99.27** | 99.25 | 99.07 | 97.90 |
| | a fifth withheld | **99.17** | 99.13 | 98.96 | 97.90 |
| ONT, 90% | none | **95.16** | 95.01 | 94.72 | n/a |
| | full | **98.74** | 98.69 | 98.18 | 95.80 |
| | a fifth withheld | **98.61** | 98.58 | 98.07 | 95.81 |
| HiFi | none | **99.56** | 99.55 | 99.54 | n/a |
| | full | **99.78** | 99.74 | 99.72 | 99.71 |
| | a fifth withheld | **99.73** | 99.67 | 99.66 | 99.69 |
| NanoSim cDNA | none | **98.98** | 98.89 | 98.87 | n/a |
| | full | **99.55** | 99.54 | 99.50 | 97.61 |
| | a fifth withheld | **99.47** | 99.44 | 99.39 | 97.92 |
| NanoSim dRNA | none | **98.59** | 98.45 | 98.44 | n/a |
| | full | **99.43** | 99.41 | 99.39 | 98.53 |
| | a fifth withheld | **99.33** | 99.30 | 99.28 | 98.55 |

Table S4: Junction recall (%) on simulated human reads: percentage of true junctions recovered exactly.

| Reads | Annotation | spearfish | minimap2 | bonefish | uLTRA |
|---|---|---|---|---|---|
| ONT, 95% | none | **96.55** | 95.82 | 95.59 | n/a |
| | full | **98.86** | 97.94 | 97.58 | 97.15 |
| | a fifth withheld | **98.73** | 97.83 | 97.46 | 97.08 |
| ONT, 90% | none | **93.70** | 92.47 | 91.79 | n/a |
| | full | **98.10** | 96.79 | 95.73 | 94.84 |
| | a fifth withheld | **97.92** | 96.68 | 95.62 | 94.75 |
| HiFi | none | **98.76** | 98.62 | 98.60 | n/a |
| | full | **99.49** | 98.83 | 98.80 | 99.02 |
| | a fifth withheld | **99.41** | 98.77 | 98.73 | 98.96 |
| NanoSim cDNA | none | **97.24** | 96.72 | 96.68 | n/a |
| | full | **98.74** | 97.59 | 97.49 | 97.53 |
| | a fifth withheld | **98.62** | 97.48 | 97.38 | 97.48 |
| NanoSim dRNA | none | **96.53** | 96.04 | 96.03 | n/a |
| | full | **98.65** | 97.19 | 97.15 | 96.67 |
| | a fifth withheld | **98.50** | 97.08 | 97.04 | 96.62 |

Table S5: Transcript quantification error (MARD) produced by `oarfish` from each mapper's alignments of simulated mouse reads.

| Reads | Annotation | spearfish | minimap2 | bonefish | uLTRA |
|---|---|---|---|---|---|
| ONT, 95% | none | **0.1247** | 0.1336 | 0.1361 | n/a |
| | full | 0.1210 | 0.1256 | 0.1297 | **0.1205** |
| ONT, 90% | none | **0.1406** | 0.1552 | 0.1628 | n/a |
| | full | **0.1335** | 0.1405 | 0.1523 | 0.1342 |
| HiFi | none | **0.1270** | 0.1300 | 0.1301 | n/a |
| | full | 0.1251 | 0.1296 | 0.1299 | **0.1215** |
| NanoSim cDNA | none | **0.2891** | 0.2971 | 0.2974 | n/a |
| | full | **0.2839** | 0.2933 | 0.2938 | 0.3029 |
| NanoSim dRNA | none | **0.2917** | 0.2961 | 0.2962 | n/a |
| | full | 0.2874 | 0.2928 | 0.2932 | **0.2859** |

Table S6: Index construction benchmarks on 32 threads: wall time, CPU time, peak memory, and on-disk index size (one build per tool).

| Genome | Tool | Wall (s) | CPU (s) | Peak (GB) | Size (GB) |
|---|---|---|---|---|---|
| Human | spearfish | 25 | 112 | 12.1 | 9.5 |
| Human | minimap2 | 36 | 85 | 19.4 | 11.8 |
| Human | bonefish | 26 | 79 | 40.3 | 12.3 |
| Mouse | spearfish | 19 | 102 | 11.7 | 8.6 |
| Mouse | minimap2 | 33 | 77 | 17.8 | 10.8 |
| Mouse | bonefish | 19 | 55 | 37.0 | 11.2 |

Table S7: Recovery of novel junctions on simulated human reads when 20% of transcripts are withheld from the supplied annotation: percentage of withheld true junctions recovered exactly (recall) and percentage of reported unannotated junctions that are true (precision).

| Reads | Measure | spearfish | minimap2 | bonefish | uLTRA |
| --- | --- | --- | --- | --- | --- |
| ONT, 95% | recall | 89.1 | 88.2 | 87.9 | **93.0** |
| | precision | **86.7** | 85.9 | 79.5 | 51.7 |
| ONT, 90% | recall | 83.8 | 85.1 | 84.5 | **88.8** |
| | precision | **78.5** | 75.9 | 62.5 | 32.9 |
| HiFi | recall | 94.7 | 94.0 | 93.9 | **96.3** |
| | precision | **97.4** | 96.2 | 95.8 | 94.0 |
| NanoSim cDNA | recall | 88.8 | 87.0 | 86.9 | **92.1** |
| | precision | 90.4 | **90.7** | 88.5 | 46.8 |
| NanoSim dRNA | recall | 88.1 | 87.5 | 87.5 | **92.5** |
| | precision | **90.3** | 90.2 | 89.6 | 61.8 |

Table S8: Same as Table S7, for simulated mouse reads.

| Reads | Measure | spearfish | minimap2 | bonefish | uLTRA |
| --- | --- | --- | --- | --- | --- |
| ONT, 95% | recall | 88.0 | 86.8 | 86.8 | **93.1** |
| | precision | **87.6** | 87.0 | 81.1 | 54.3 |
| ONT, 90% | recall | 81.9 | 83.8 | 83.3 | **88.8** |
| | precision | **79.7** | 76.7 | 63.8 | 35.2 |
| HiFi | recall | 94.3 | 93.3 | 93.3 | **96.4** |
| | precision | **97.7** | 96.3 | 95.9 | 94.7 |
| NanoSim cDNA | recall | 88.0 | 85.5 | 85.5 | **92.3** |
| | precision | 90.6 | **91.8** | 89.8 | 54.5 |
| NanoSim dRNA | recall | 87.2 | 86.3 | 86.2 | **93.0** |
| | precision | 90.7 | **91.5** | 90.8 | 64.8 |

Table S9: Alignment counts underlying Table 3 (without an annotation): total reads mapped, mapped reads containing at least one junction, total junctions reported, and mean junctions per spliced read.

| Reads | Tool | Reads mapped | Spliced reads | Junctions | Per spliced read |
| --- | --- | --- | --- | --- | --- |
| Human PCR cDNA (UHRR) | spearfish | 43,354 | 36,138 | 290,680 | 8.04 |
| | minimap2 | 42,919 | 35,675 | 287,874 | 8.07 |
| | bonefish | 42,918 | 35,670 | 287,556 | 8.06 |
| Human PCR cDNA (LB) | spearfish | 47,686 | 39,931 | 165,343 | 4.14 |
| | minimap2 | 47,023 | 37,918 | 157,992 | 4.17 |
| | bonefish | 47,019 | 37,898 | 157,806 | 4.16 |
| Human direct RNA | spearfish | 107,763 | 73,390 | 453,889 | 6.18 |
| | minimap2 | 106,777 | 71,982 | 448,404 | 6.23 |
| | bonefish | 106,775 | 71,980 | 448,353 | 6.23 |
| Human PacBio | spearfish | 73,529 | 70,224 | 980,163 | 13.96 |
| | minimap2 | 73,523 | 70,163 | 979,318 | 13.96 |
| | bonefish | 73,523 | 70,163 | 979,231 | 13.96 |
| Mouse PCR cDNA, short | spearfish | 179,948 | 144,787 | 584,563 | 4.04 |
| | minimap2 | 177,887 | 107,310 | 453,391 | 4.23 |
| | bonefish | 177,886 | 107,287 | 453,242 | 4.22 |
| Mouse cDNA, Q≥10 | spearfish | 193,838 | 98,448 | 557,498 | 5.66 |
| | minimap2 | 192,170 | 96,717 | 548,955 | 5.68 |
| | bonefish | 192,170 | 96,717 | 548,792 | 5.67 |
| Mouse direct RNA | spearfish | 136,019 | 74,979 | 520,063 | 6.94 |
| | minimap2 | 135,526 | 74,575 | 512,988 | 6.88 |
| | bonefish | 135,485 | 74,501 | 511,843 | 6.87 |
| Mouse direct RNA, Q≥10 | spearfish | 182,162 | 99,729 | 689,000 | 6.91 |
| | minimap2 | 177,369 | 96,436 | 674,835 | 7.00 |
| | bonefish | 177,369 | 96,435 | 674,769 | 7.00 |
| Mouse direct RNA, muscle | spearfish | 181,109 | 96,845 | 551,045 | 5.69 |
| | minimap2 | 175,668 | 91,839 | 528,357 | 5.75 |
| | bonefish | 175,667 | 91,837 | 528,212 | 5.75 |
| Mouse PacBio | spearfish | 192,773 | 155,547 | 1,133,061 | 7.28 |
| | minimap2 | 192,723 | 155,305 | 1,131,441 | 7.29 |
| | bonefish | 192,723 | 155,305 | 1,131,420 | 7.29 |
| Mouse Kinnex FLNC | spearfish | 187,481 | 133,699 | 826,133 | 6.18 |
| | minimap2 | 187,455 | 133,902 | 826,063 | 6.17 |
| | bonefish | 187,455 | 133,902 | 826,057 | 6.17 |

Table S10: Disagreeing introns between `spearfish` (sf) and `minimap2` (mm2) within experimental reads mapped with the full annotation. Reads are included when both mappers report spliced alignments at overlapping genomic coordinates. Within the shared aligned span, an intron reported by only one mapper is paired with the single overlapping intron from the other mapper. The table reports pairs where exactly one intron is annotated: the pair count, how many unannotated introns have a canonical motif, and how often the read has fewer edits against each mapper's spliced genomic sequence over the window spanning 50 bases upstream to 50 bases downstream of the differing pair.

| Reads | Reads compared | Pairs | mm2 annotated only | sf canonical | sf fewer edits | mm2 fewer | sf annotated only | mm2 canonical | sf fewer edits | mm2 fewer |
|---|---:|---:|---:|---:|---:|---:|---:|---:|---:|---:|
| Human PCR cDNA (UHRR) | 35,525 | 1,029 | 111 | 100 | 84 | 26 | 69 | 49 | 38 | 21 |
| Human PCR cDNA (LB) | 37,588 | 669 | 49 | 43 | 29 | 18 | 64 | 53 | 23 | 35 |
| Human direct RNA | 71,672 | 772 | 193 | 181 | 186 | 7 | 104 | 55 | 57 | 36 |
| Human PacBio | 70,057 | 1,563 | 113 | 98 | 89 | 23 | 53 | 18 | 13 | 31 |
| Mouse PCR cDNA, short | 105,956 | 1,525 | 76 | 72 | 61 | 14 | 161 | 135 | 63 | 66 |
| Mouse cDNA, Q $\geq$10 | 96,195 | 1,272 | 206 | 187 | 166 | 39 | 168 | 41 | 140 | 21 |
| Mouse direct RNA | 72,061 | 924 | 358 | 312 | 272 | 83 | 84 | 44 | 44 | 31 |
| Mouse direct RNA, Q $\geq$10 | 96,187 | 1,040 | 423 | 388 | 341 | 80 | 90 | 38 | 57 | 26 |
| Mouse direct RNA, muscle | 91,386 | 916 | 388 | 368 | 174 | 209 | 76 | 32 | 49 | 17 |
| Mouse PacBio | 154,996 | 1,542 | 183 | 160 | 168 | 13 | 39 | 13 | 20 | 18 |
| Mouse Kinnex FLNC | 133,680 | 656 | 61 | 55 | 50 | 11 | 16 | 7 | 6 | 8 |

Table S11: Spearman rank correlation between transcript abundances estimated by `oarfish` from each mapper's alignments and true simulated human read counts.

| Reads | Annotation | spearfish | minimap2 | bonefish | uLTRA |
|---|---|---:|---:|---:|---:|
| ONT, 95% | none | **0.8439** | 0.8351 | 0.8327 | n/a |
| | full | **0.8490** | 0.8433 | 0.8391 | 0.8465 |
| ONT, 90% | none | **0.8300** | 0.8162 | 0.8087 | n/a |
| | full | **0.8384** | 0.8302 | 0.8193 | 0.8347 |
| HiFi | none | **0.8410** | 0.8390 | 0.8386 | n/a |
| | full | 0.8438 | 0.8399 | 0.8392 | **0.8450** |
| NanoSim cDNA | none | **0.6883** | 0.6803 | 0.6800 | n/a |
| | full | **0.6958** | 0.6843 | 0.6836 | 0.6757 |
| NanoSim dRNA | none | **0.6799** | 0.6769 | 0.6767 | n/a |
| | full | 0.6856 | 0.6801 | 0.6798 | **0.6870** |

Table S12: Same as Table S11, for simulated mouse reads.

| Reads | Annotation | spearfish | minimap2 | bonefish | uLTRA |
|---|---|---:|---:|---:|---:|
| ONT, 95% | none | **0.8699** | 0.8588 | 0.8567 | n/a |
| | full | 0.8737 | 0.8701 | 0.8663 | **0.8765** |
| ONT, 90% | none | **0.8559** | 0.8412 | 0.8348 | n/a |
| | full | 0.8632 | 0.8584 | 0.8480 | **0.8643** |
| HiFi | none | **0.8679** | 0.8649 | 0.8647 | n/a |
| | full | 0.8702 | 0.8656 | 0.8652 | **0.8759** |
| NanoSim cDNA | none | **0.7345** | 0.7228 | 0.7226 | n/a |
| | full | **0.7412** | 0.7298 | 0.7290 | 0.7289 |
| NanoSim dRNA | none | **0.7257** | 0.7182 | 0.7181 | n/a |
| | full | 0.7310 | 0.7253 | 0.7248 | **0.7341** |

Table S13: Spearman rank correlation as in Table S11, computed over all annotated human transcripts, with a true count of zero for transcripts without simulated reads.

| Reads | Annotation | spearfish | minimap2 | bonefish | uLTRA |
|---|---|---:|---:|---:|---:|
| ONT, 95% | none | **0.9217** | 0.9152 | 0.9137 | n/a |
| | full | **0.9250** | 0.9210 | 0.9182 | 0.9220 |
| ONT, 90% | none | **0.9102** | 0.8991 | 0.8945 | n/a |
| | full | **0.9158** | 0.9100 | 0.9023 | 0.9113 |
| HiFi | none | **0.9200** | 0.9182 | 0.9180 | n/a |
| | full | 0.9217 | 0.9187 | 0.9183 | **0.9220** |
| NanoSim cDNA | none | **0.7969** | 0.7930 | 0.7927 | n/a |
| | full | **0.8029** | 0.7963 | 0.7954 | 0.7794 |
| NanoSim dRNA | none | **0.7807** | 0.7789 | 0.7788 | n/a |
| | full | **0.7855** | 0.7817 | 0.7813 | 0.7831 |

Table S14: Same as Table S13, for simulated mouse reads.

| Reads | Annotation | spearfish | minimap2 | bonefish | uLTRA |
|---|---|---:|---:|---:|---:|
| ONT, 95% | none | **0.9314** | 0.9236 | 0.9224 | n/a |
| | full | **0.9344** | 0.9311 | 0.9286 | **0.9344** |
| ONT, 90% | none | **0.9182** | 0.9067 | 0.9027 | n/a |
| | full | **0.9237** | 0.9189 | 0.9116 | 0.9218 |
| HiFi | none | **0.9310** | 0.9295 | 0.9294 | n/a |
| | full | 0.9329 | 0.9299 | 0.9296 | **0.9355** |
| NanoSim cDNA | none | **0.8300** | 0.8238 | 0.8235 | n/a |
| | full | **0.8354** | 0.8290 | 0.8282 | 0.8152 |
| NanoSim dRNA | none | **0.8147** | 0.8103 | 0.8102 | n/a |
| | full | **0.8187** | 0.8152 | 0.8147 | 0.8168 |

Table S15: Number of annotated human transcripts without simulated reads to which `oarfish` assigns at least one read from each mapper's alignments (lower is better).

| Reads | Annotation | spearfish | minimap2 | bonefish | uLTRA |
|---|---|---:|---:|---:|---:|
| ONT, 95% | none | **3106** | 3694 | 3691 | n/a |
| | full | **2803** | 3155 | 3285 | 3338 |
| ONT, 90% | none | **4438** | 5339 | 5388 | n/a |
| | full | **3944** | 4478 | 4768 | 4644 |
| HiFi | none | **3325** | 3461 | 3466 | n/a |
| | full | **3180** | 3399 | 3434 | 3379 |
| NanoSim cDNA | none | **11714** | 11780 | 11796 | n/a |
| | full | **11236** | 11422 | 11522 | 13273 |
| NanoSim dRNA | none | 13694 | 13625 | **13619** | n/a |
| | full | **13266** | 13316 | 13362 | 14098 |

Table S16: Same as Table S15, for simulated mouse reads.

| Reads | Annotation | spearfish | minimap2 | bonefish | uLTRA |
|---|---|---:|---:|---:|---:|
| ONT, 95% | none | **2639** | 3268 | 3269 | n/a |
| | full | **2372** | 2683 | 2825 | 2832 |
| ONT, 90% | none | **4083** | 4877 | 4888 | n/a |
| | full | **3621** | 4035 | 4324 | 4296 |
| HiFi | none | **2561** | 2613 | 2615 | n/a |
| | full | **2393** | 2585 | 2601 | 2551 |
| NanoSim cDNA | none | **7950** | 8081 | 8106 | n/a |
| | full | **7533** | 7687 | 7780 | 10083 |
| NanoSim dRNA | none | **9533** | 9689 | 9695 | n/a |
| | full | **9318** | 9334 | 9405 | 10277 |

Table S17: Quantification of simulated human reads whose transcript abundances are those estimated for an experimental sample (SG-NEx H9 cDNA, replicate 2, run 4): MARD and Spearman correlation over expressed transcripts, Spearman correlation over all annotated transcripts, number of unexpressed transcripts assigned at least one read, and estimated reads on those transcripts. The best value in each row is in bold.

| Reads | Annotation | Measure | spearfish | minimap2 | bonefish | uLTRA |
|---|---|---|---|---|---|---|
| ONT, 95% | none | MARD, expressed | **0.1586** | 0.1665 | 0.1703 | n/a |
| | | Spearman, expressed | **0.8624** | 0.8547 | 0.8527 | n/a |
| | | Spearman, all | **0.8219** | 0.8155 | 0.8130 | n/a |
| | | unexpressed with reads | **3210** | 3396 | 3438 | n/a |
| | | reads on unexpressed | **8013** | 8999 | 9034 | n/a |
| | full | MARD, expressed | **0.1549** | 0.1592 | 0.1651 | 0.1605 |
| | | Spearman, expressed | **0.8666** | 0.8624 | 0.8590 | 0.8632 |
| | | Spearman, all | **0.8235** | 0.8213 | 0.8175 | 0.8160 |
| | | unexpressed with reads | 3290 | **3219** | 3339 | 3667 |
| | | reads on unexpressed | 8084 | **8026** | 8344 | 9298 |
| HiFi | none | MARD, expressed | **0.1622** | 0.1642 | 0.1644 | n/a |
| | | Spearman, expressed | **0.8643** | 0.8632 | 0.8630 | n/a |
| | | Spearman, all | **0.8331** | 0.8312 | 0.8309 | n/a |
| | | unexpressed with reads | **1806** | 1895 | 1897 | n/a |
| | | reads on unexpressed | **4910** | 5865 | 5872 | n/a |
| | full | MARD, expressed | **0.1600** | 0.1633 | 0.1638 | 0.1604 |
| | | Spearman, expressed | **0.8683** | 0.8656 | 0.8643 | 0.8666 |
| | | Spearman, all | **0.8354** | 0.8320 | 0.8314 | 0.8340 |
| | | unexpressed with reads | **1734** | 1875 | 1886 | 1812 |
| | | reads on unexpressed | **4400** | 5384 | 5689 | 4599 |

Table S18: Quantification error (MARD) of `oarfish` estimates against known concentrations for spike-in transcripts in two experimental human PCR cDNA datasets mapped to GRCh38 plus spike-in sequences, for $n$ transcripts per spike-in class.

| Reads | Spike-ins | n | Annotation | spearfish | minimap2 | bonefish | uLTRA |
|---|---|---|---|---|---|---|---|
| PCR cDNA (LB) | SIRV isoforms | 69 | none | **0.461** | **0.461** | **0.461** | n/a |
| | | | full | 0.461 | 0.458 | 0.458 | **0.456** |
| | long SIRVs | 15 | none | 0.452 | **0.447** | **0.447** | n/a |
| | | | full | 0.452 | **0.447** | **0.447** | 0.452 |
| | ERCC | 92 | none | **0.784** | **0.784** | **0.784** | n/a |
| | | | full | **0.784** | **0.784** | **0.784** | 0.785 |
| PCR cDNA (UHRR) | SIRV isoforms | 69 | none | 0.465 | 0.464 | **0.463** | n/a |
| | | | full | 0.465 | 0.461 | 0.460 | **0.458** |
| | long SIRVs | 15 | none | **0.525** | **0.525** | **0.525** | n/a |
| | | | full | **0.524** | 0.525 | 0.525 | **0.524** |
| | ERCC | 92 | none | **0.599** | **0.599** | **0.599** | n/a |
| | | | full | **0.599** | **0.599** | **0.599** | **0.599** |

Table S19: Percentage of simulated *D. melanogaster* reads placed at the true genomic locus.

| Reads | Annotation | spearfish | minimap2 | bonefish | uLTRA |
|---|---|---|---|---|---|
| ONT, 95% | none | **98.16** | 97.95 | 97.95 | n/a |
| | full | 98.22 | 97.95 | 97.95 | **98.45** |
| | a fifth withheld | 98.21 | 97.95 | 97.95 | **98.44** |
| ONT, 90% | none | **97.75** | 97.49 | 97.49 | n/a |
| | full | 97.84 | 97.49 | 97.49 | **98.22** |
| | a fifth withheld | 97.82 | 97.49 | 97.49 | **98.19** |
| HiFi | none | **98.41** | 98.19 | 98.19 | n/a |
| | full | 98.47 | 98.19 | 98.20 | **98.57** |
| | a fifth withheld | 98.46 | 98.19 | 98.20 | **98.56** |
| NanoSim cDNA | none | **97.56** | 95.21 | 95.21 | n/a |
| | full | **97.60** | 95.21 | 95.21 | 96.50 |
| | a fifth withheld | **97.59** | 95.21 | 95.21 | 96.49 |
| NanoSim dRNA | none | **97.81** | 97.10 | 97.10 | n/a |
| | full | 97.84 | 97.10 | 97.10 | **97.85** |
| | a fifth withheld | **97.84** | 97.10 | 97.10 | 97.83 |

Table S20: Junction precision (%) on simulated *D. melanogaster* reads.

| Reads | Annotation | spearfish | minimap2 | bonefish | uLTRA |
|---|---|---|---|---|---|
| ONT, 95% | none | **97.84** | 97.79 | 97.78 | n/a |
| | full | **99.54** | 99.53 | 99.50 | 98.34 |
| | a fifth withheld | **99.39** | 99.33 | 99.30 | 98.29 |
| ONT, 90% | none | **95.72** | 95.70 | 95.66 | n/a |
| | full | **99.35** | 99.26 | 99.18 | 96.73 |
| | a fifth withheld | **99.05** | 99.00 | 98.92 | 96.63 |
| HiFi | none | 99.58 | **99.61** | 99.60 | n/a |
| | full | **99.81** | 99.78 | 99.75 | 99.77 |
| | a fifth withheld | **99.78** | 99.73 | 99.70 | 99.74 |
| NanoSim cDNA | none | 99.02 | **99.03** | **99.03** | n/a |
| | full | 99.63 | **99.64** | 99.63 | 99.24 |
| | a fifth withheld | **99.56** | 99.50 | 99.49 | 99.23 |
| NanoSim dRNA | none | **98.79** | 98.70 | 98.70 | n/a |
| | full | **99.64** | 99.62 | 99.61 | 98.94 |
| | a fifth withheld | **99.56** | 99.47 | 99.46 | 98.92 |

Table S21: Junction recall (%) on simulated *D. melanogaster* reads.

| Reads | Annotation | spearfish | minimap2 | bonefish | uLTRA |
|---|---|---|---|---|---|
| ONT, 95% | none | **97.06** | 96.60 | 96.58 | n/a |
| | full | **99.22** | 98.56 | 98.49 | 97.52 |
| | a fifth withheld | **98.96** | 98.35 | 98.28 | 97.44 |
| ONT, 90% | none | **94.70** | 94.01 | 93.91 | n/a |
| | full | **98.88** | 97.96 | 97.78 | 95.68 |
| | a fifth withheld | **98.43** | 97.68 | 97.50 | 95.52 |
| HiFi | none | **98.93** | 98.83 | 98.83 | n/a |
| | full | **99.55** | 99.08 | 99.00 | 99.06 |
| | a fifth withheld | **99.46** | 99.02 | 98.95 | 99.02 |
| NanoSim cDNA | none | **97.64** | 97.22 | 97.21 | n/a |
| | full | **98.98** | 98.05 | 98.02 | 97.84 |
| | a fifth withheld | **98.80** | 97.90 | 97.87 | 97.78 |
| NanoSim dRNA | none | **97.09** | 96.69 | 96.68 | n/a |
| | full | **99.01** | 97.73 | 97.71 | 97.08 |
| | a fifth withheld | **98.78** | 97.58 | 97.56 | 97.04 |

Table S22: Transcript quantification error (MARD) produced by `oarfish` from each mapper's alignments of simulated *D. melanogaster* reads.

| Reads | Annotation | spearfish | minimap2 | bonefish | uLTRA |
|---|---|---|---|---|---|
| ONT, 95% | none | **0.1280** | 0.1326 | 0.1327 | n/a |
| | full | 0.1253 | 0.1292 | 0.1296 | **0.1113** |
| ONT, 90% | none | **0.1360** | 0.1418 | 0.1423 | n/a |
| | full | 0.1320 | 0.1372 | 0.1380 | **0.1172** |
| HiFi | none | **0.1352** | 0.1374 | 0.1375 | n/a |
| | full | 0.1333 | 0.1362 | 0.1367 | **0.1169** |
| NanoSim cDNA | none | **0.2907** | 0.2966 | 0.2966 | n/a |
| | full | 0.2883 | 0.2949 | 0.2950 | **0.2540** |
| NanoSim dRNA | none | **0.2893** | 0.2901 | 0.2901 | n/a |
| | full | 0.2868 | 0.2888 | 0.2889 | **0.2658** |

Table S23: Percentage of simulated zebrafish reads placed at the true genomic locus.

| Reads | Annotation | spearfish | minimap2 | bonefish | uLTRA |
|---|---|---|---|---|---|
| ONT, 95% | none | **98.87** | 98.55 | 98.54 | n/a |
| | full | 99.03 | 98.65 | 98.64 | **99.18** |
| | a fifth withheld | 98.82 | 98.63 | 98.62 | **99.13** |
| ONT, 90% | none | **98.44** | 98.15 | 98.14 | n/a |
| | full | 98.64 | 98.25 | 98.23 | **98.98** |
| | a fifth withheld | 98.37 | 98.24 | 98.22 | **98.90** |
| HiFi | none | **99.19** | 98.84 | 98.84 | n/a |
| | full | **99.33** | 98.94 | 98.94 | 99.32 |
| | a fifth withheld | 99.21 | 98.92 | 98.92 | **99.27** |
| NanoSim cDNA | none | **98.25** | 95.91 | 95.91 | n/a |
| | full | **98.48** | 95.99 | 95.98 | 97.25 |
| | a fifth withheld | **98.31** | 95.97 | 95.97 | 97.12 |
| NanoSim dRNA | none | **98.87** | 98.03 | 98.02 | n/a |
| | full | **99.06** | 98.12 | 98.11 | 98.99 |
| | a fifth withheld | 98.87 | 98.10 | 98.09 | **98.92** |

Table S24: Junction precision (%) on simulated zebrafish reads.

| Reads | Annotation | spearfish | minimap2 | bonefish | uLTRA |
|---|---|---|---|---|---|
| ONT, 95% | none | **96.75** | 96.67 | 96.55 | n/a |
| | full | **99.20** | 98.91 | 98.70 | 97.95 |
| | a fifth withheld | **98.78** | 98.60 | 98.40 | 97.76 |
| ONT, 90% | none | **94.43** | 94.31 | 94.04 | n/a |
| | full | **99.00** | 98.65 | 98.20 | 96.30 |
| | a fifth withheld | **98.34** | 98.18 | 97.75 | 96.01 |
| HiFi | none | 98.63 | **98.82** | 98.78 | n/a |
| | full | 99.43 | 99.29 | 99.11 | **99.44** |
| | a fifth withheld | 99.28 | 99.18 | 99.02 | **99.31** |
| NanoSim cDNA | none | **98.24** | 98.23 | 98.17 | n/a |
| | full | **99.34** | 99.15 | 99.04 | 98.71 |
| | a fifth withheld | **99.06** | 98.95 | 98.84 | 98.65 |
| NanoSim dRNA | none | **97.83** | 97.76 | 97.72 | n/a |
| | full | **99.31** | 99.07 | 98.98 | 98.43 |
| | a fifth withheld | **98.96** | 98.84 | 98.75 | 98.34 |

Table S25: Junction recall (%) on simulated zebrafish reads.

| Reads | Annotation | spearfish | minimap2 | bonefish | uLTRA |
|---|---|---|---|---|---|
| ONT, 95% | none | **94.81** | 94.16 | 93.94 | n/a |
| | full | **98.26** | 97.03 | 96.64 | 96.95 |
| | a fifth withheld | **97.65** | 96.67 | 96.30 | 96.57 |
| ONT, 90% | none | **92.12** | 90.94 | 90.36 | n/a |
| | full | **97.80** | 96.13 | 95.25 | 94.96 |
| | a fifth withheld | **96.87** | 95.60 | 94.74 | 94.41 |
| HiFi | none | 96.95 | **97.23** | 97.19 | n/a |
| | full | **98.65** | 98.19 | 97.83 | 98.61 |
| | a fifth withheld | **98.38** | 98.02 | 97.70 | 98.34 |
| NanoSim cDNA | none | **95.78** | 95.39 | 95.31 | n/a |
| | full | **98.07** | 96.77 | 96.62 | 97.05 |
| | a fifth withheld | **97.58** | 96.54 | 96.39 | 96.84 |
| NanoSim dRNA | none | **94.99** | 94.66 | 94.63 | n/a |
| | full | **98.09** | 96.38 | 96.27 | 96.15 |
| | a fifth withheld | **97.47** | 96.13 | 96.01 | 95.96 |

Table S26: Agreement with the complete Ensembl annotation for 100,000 experimental zebrafish PacBio reads: percentage of reported junctions that are annotated and percentage of spliced reads whose junctions are all annotated. For the run with 20% of transcripts withheld, the final row shows the percentage of reported unannotated junctions present in a withheld transcript.

| Annotation | Measure | spearfish | minimap2 | bonefish | uLTRA |
|---|---|---|---|---|---|
| none | junctions annotated | **99.65** | 99.58 | 99.58 | n/a |
| | reads, all junctions annotated | **94.54** | 92.88 | 92.87 | n/a |
| full | junctions annotated | **99.70** | 99.65 | 99.65 | 99.56 |
| | reads, all junctions annotated | **94.98** | 94.50 | 94.48 | 92.62 |
| a fifth withheld | junctions annotated | **99.70** | 99.65 | 99.64 | 99.55 |
| | reads, all junctions annotated | **94.95** | 94.46 | 94.45 | 92.49 |
| | new junctions in the withheld part | **88.03** | 86.37 | 86.19 | 83.09 |

Table S27: Transcript models reconstructed by IsoQuant on the spike-in contig of two experimental PCR cDNA datasets after removing the 60 spliced SIRV transcripts from the annotation given to both the mapper and IsoQuant: SIRV isoforms recovered by exact intron chain and additional models with any other intron chain.

| Reads | Measure | spearfish | minimap2 | bonefish |
|---|---|---|---|---|
| Human PCR cDNA (UHRR) | spike-in transcripts found | 31 | 31 | 31 |
| | other models on the spike-in contig | 6 | 7 | 7 |
| Human PCR cDNA (LB) | spike-in transcripts found | 32 | 32 | 32 |
| | other models on the spike-in contig | 8 | 9 | 9 |

#### S2 Component ablation

To quantify how much each component of `spearfish` contributes to accuracy, we disabled one component at a time and remapped the five simulated human datasets (Table S28).

Terminal junction resolution past the outermost anchors (Section 2.6) has the largest overall effect. Disabling it lowers exact intron-chain recovery by 5.3 to 9.4 percentage points without an annotation and by 7.7 to 14.7 percentage points with one, because short terminal exons frequently contain no level-3 seed

Table S28: Ablation on simulated human reads: exact intron chain percentage for the full mapper (first row) and change in percentage points when each component is disabled individually. The first five numeric columns show annotation-free runs, and the last five show runs with the full annotation. The final three rows apply only to annotated runs: disabling the re-examination rule for unannotated junctions joining two annotated sites (Section 2.8), setting to zero the motif cost of an annotated site with an annotated neighbor, and supplying the annotation solely as a list of introns without exon intervals. NS: NanoSim.

| Part switched off | ONT, 95% | ONT, 90% | HiFi | NS cDNA | NS dRNA | ONT, 95% | ONT, 90% | HiFi | NS cDNA | NS dRNA |
|---|---|---|---|---|---|---|---|---|---|---|
| none (%) | 85.5 | 75.4 | 94.4 | 87.8 | 87.3 | 94.5 | 91.1 | 97.6 | 93.8 | 94.8 |
| level-2 table | −4.21 | −6.09 | −2.49 | −4.47 | −5.25 | −0.39 | −0.98 | −0.06 | −0.75 | −0.14 |
| splice-site search | −0.24 | −0.17 | −0.23 | −0.02 | −0.16 | 0.00 | 0.00 | 0.00 | 0.00 | 0.00 |
| words and scan | −0.24 | −0.60 | −0.01 | −0.20 | −0.05 | −0.01 | −0.03 | 0.00 | +0.10 | 0.00 |
| read-end junctions | −7.29 | −9.35 | −5.29 | −6.73 | −8.37 | −10.88 | −14.73 | −7.66 | −10.88 | −13.44 |
| seed pairs | −0.16 | −0.38 | −0.04 | −0.44 | −0.14 | −0.19 | −0.50 | −0.03 | −0.46 | −0.16 |
| rules for repeats | −0.03 | −0.05 | −0.03 | −0.03 | −0.03 | −0.04 | −0.05 | −0.03 | −0.03 | −0.04 |
| further chains at a locus | −0.01 | −0.02 | −0.01 | −0.01 | −0.01 | −0.02 | −0.03 | −0.01 | −0.02 | −0.02 |
| lower cut for few anchors | −0.01 | −0.03 | 0.00 | −0.01 | −0.01 | −0.01 | −0.04 | 0.00 | −0.01 | −0.01 |
| merged seeding passes | 0.00 | −0.01 | 0.00 | −0.01 | −0.01 | 0.00 | −0.01 | 0.00 | −0.01 | −0.01 |
| junctions of two known sites | n/a | n/a | n/a | n/a | n/a | −0.13 | −0.24 | −0.01 | −0.04 | −0.05 |
| motif cost at neighboring known sites | n/a | n/a | n/a | n/a | n/a | −0.33 | −0.75 | 0.00 | −0.15 | −0.20 |
| known exons | n/a | n/a | n/a | n/a | n/a | −0.25 | −0.52 | −0.06 | −0.11 | −0.08 |

and are otherwise clipped. The positional level-2 core table ranks second, contributing 2.5 to 6.1 percentage points without an annotation. With an annotation, its marginal contribution falls below 1 percentage point because annotated exons serve as candidate windows in the same introns. Disabling either the AG…GT splice-site scan or the short-word and approximate scan changes overall exact-chain recovery by at most 0.6 percentage points, because their impact is concentrated on the short exons they target. On 95% ONT reads, recall of internal exons under 10 bases drops by 6.8 percentage points without the splice-site search, and recall of exons of 10 to 19 bases drops by 3.9 percentage points without short words and the approximate scan (Table S29). Level-2 seed pairs (Section S4) contribute 0.03 to 0.50 percentage points, primarily by rescuing noisy reads that would otherwise remain unmapped. The repeat-read anchor rules (Section 2.3) add 0.03 to 0.05 percentage points on human reads, whereas on *D. melanogaster* reads they account for 0.5 to 1.0 percentage points (Table S31). The three additions comprising the wider candidate search have modest individual effects on this aggregate metric. Building additional chains within a locus (Section 2.3), lowering the chain-score threshold when the top chain has fewer than 25 anchors (Section 2.3), and scoring hits from both seeding passes together (Section S4) each change exact intron-chain recovery by at most 0.04 percentage points on human reads. On *D. melanogaster* reads, additional chains within a locus contribute up to 0.13 percentage points, while the other two changes contribute at most 0.01.

When an annotation is provided, a reported junction can pair two individually annotated splice sites that do not form an annotated intron together. Near a true intron, such cross-pairings frequently result from sequencing errors. Re-examining these junctions (Section 2.8) adds 0.01 to 0.24 percentage points of exact intron-chain recovery, with the largest gain at 90% ONT accuracy (Table S28). Its main impact appears on novel junctions. In the 20%-withheld regime, enabling this check raises novel-junction precision by 0.1 to 2.2 percentage points (from 76.3% to 78.5% at 90% ONT accuracy) while reducing novel-junction recall by 0.2 to 0.4 percentage points.

Two annotated splice sites a few bases apart differ only in the fit of the read bases next to the junction unless the standard splice motif is preferred (Section 2.8). With that motif cost set to zero, exact intron-chain recovery falls by 0.15 to 0.75 percentage points on the four ONT datasets, with the largest drop at 90% ONT accuracy, and does not change on HiFi reads (Table S28).

The annotation supplies `spearfish` with exon intervals as well as introns, whereas `minimap2` and `bonefish` read only introns and splice sites from the same file. To test whether annotated exons account for `spearfish`'s larger gain from an annotation, we supplied the annotation solely as a list of its 696,803 distinct introns, a format accepted by all three mappers (on a 20,000-read sample, `minimap2` produced identical output from the intron list and from full transcript models). Without annotated exons, exact intron-chain recovery drops by only 0.06 to 0.52 percentage points (Table S28, last row), representing 1 to 3% of the total annotation gain, and `spearfish`'s lead over `minimap2` remains 3.1 to 6.9 percentage points. Nearly all of the annotation advantage therefore comes from using known junctions as search candidates rather than from the extra exon information.

Because the primary simulated reads lack poly(A) tails, disabling the processed-pseudogene rule (Section 2.7) changes simulated exact-chain recovery by at most 0.01 percentage points. On experimental cDNA reads, however, the effect is dramatic (Table S30). On the short mouse PCR cDNA dataset, `spearfish` reports 144,787 spliced reads with the rule enabled vs. 84,814 with it disabled. Trimming poly(A) tails beforehand raises the no-rule count to 123,433, indicating that poly(A) tails account for roughly two-thirds of the reads redirected from processed pseudogenes to parent genes by this rule (the remaining third stemming from junction-adjacent alignment losses, as examined in Section 3.5).

Table S29: Ablation on short exons and short terminal blocks (lengths in bases) on simulated human ONT reads at 95% accuracy without an annotation: recall (%) for the full mapper (first row) and change in percentage points when each component is disabled.

| Part switched off | Exons <10 | 10-19 | 20-29 | End blocks 10-19 | 20-29 |
|---|---:|---:|---:|---:|---:|
| none (%) | 26.3 | 81.1 | 91.7 | 49.8 | 82.8 |
| level-2 table | −8.2 | −8.8 | −4.2 | −3.1 | −30.2 |
| splice-site search | −6.8 | −0.9 | −0.1 | −8.1 | −1.1 |
| words and scan | −0.6 | −3.9 | −2.7 | 0.0 | −0.1 |
| read-end junctions | −0.1 | −1.8 | −1.8 | −48.3 | −62.5 |
| seed pairs | −0.6 | 0.0 | −0.2 | −0.1 | 0.0 |
| rules for repeats | 0.0 | 0.0 | 0.0 | 0.0 | 0.0 |

Table S30: Spliced reads reported by `spearfish` on experimental cDNA datasets without an annotation, with and without the processed-pseudogene rule (Section 2.7). The final row repeats the dataset above it after trimming poly(A) tails from the reads.

| Reads | Reads mapped | Spliced, with the rule | Spliced, without |
|---|---:|---:|---:|
| Human PCR cDNA (UHRR) | 43,354 | 36,138 | 35,112 |
| Human PCR cDNA (LB) | 47,686 | 39,931 | 36,470 |
| Mouse PCR cDNA, short | 179,948 | 144,787 | 84,814 |
| the same, tails cut | 179,873 | 144,854 | 123,433 |

Table S31: Ablation of the repeat-read rules (adaptive 256-occurrence cap and per-core locus weight deduplication) and of the three parts of the wider candidate search on simulated *D. melanogaster* reads: change in exact intron-chain recovery and true-locus placement, in percentage points.

| Part switched off | Measure | Annotation | ONT, 95% | ONT, 90% | HiFi | NS cDNA | NS dRNA |
| --- | --- | --- | ---: | ---: | ---: | ---: | ---: |
| rules for repeats | Exact intron chain | none | −0.95 | −0.90 | −0.96 | −0.55 | −0.53 |
| | | full | −0.96 | −0.93 | −0.97 | −0.55 | −0.53 |
| | True locus | none | −0.94 | −0.88 | −0.96 | −0.54 | −0.52 |
| | | full | −0.95 | −0.91 | −0.96 | −0.54 | −0.52 |
| further chains at a locus | Exact intron chain | none | −0.07 | −0.11 | −0.02 | −0.04 | −0.04 |
| | | full | −0.08 | −0.13 | −0.03 | −0.04 | −0.04 |
| | True locus | none | −0.06 | −0.11 | −0.01 | −0.03 | −0.03 |
| | | full | −0.08 | −0.13 | −0.03 | −0.04 | −0.04 |
| lower cut for few anchors | Exact intron chain | none | 0.00 | 0.00 | 0.00 | 0.00 | 0.00 |
| | | full | 0.00 | −0.01 | 0.00 | 0.00 | 0.00 |
| | True locus | none | 0.00 | 0.00 | 0.00 | 0.00 | 0.00 |
| | | full | 0.00 | −0.01 | 0.00 | 0.00 | 0.00 |
| merged seeding passes | Exact intron chain | none | 0.00 | −0.01 | 0.00 | −0.01 | 0.00 |
| | | full | 0.00 | −0.01 | 0.00 | −0.01 | 0.00 |
| | True locus | none | 0.00 | −0.01 | 0.00 | −0.01 | 0.00 |
| | | full | 0.00 | −0.01 | 0.00 | −0.01 | 0.00 |

#### S3 Reads with poly(A) tails

Standard simulated reads terminate cleanly at the annotated 3′ transcript boundary, whereas experimental cDNA and direct RNA reads extend into a non-genomic poly(A) tail. A poly(A) tail can degrade spliced mapping in two ways: it can align to an A-rich genomic tract at the parent gene or at a processed pseudogene (Section 3.5), and counting the tail among unexplained end bases can prevent the mapper from running short-exon searches for a small terminal exon immediately upstream of the tail (Section 2.6). To measure these effects against a known ground truth, we appended synthetic poly(A) tails to every read in three simulated human datasets. Tail lengths were sampled from the empirical tail-length distribution measured in the experimental human PCR cDNA (UHRR) dataset (median 29 bases; 10th percentile under 19 bases; 90th percentile over 52 bases). Sense-strand reads had `A` runs appended to their 3′ end and antisense-strand reads had `T` runs prepended to their 5′ end, with base errors introduced at 0.2% for HiFi and 5% for the two ONT datasets.

With synthetic poly(A) tails present, `spearfish` matches its untailed exact intron-chain recovery within 0.01 percentage points across all three datasets (Table S32). `minimap2` and `bonefish` are unaffected on HiFi reads but drop by up to 0.19 percentage points on NanoSim cDNA reads. This experiment directly motivated the tail-truncation rule in Section 2.6. Prior to adding it, `spearfish` lost exact intron chains on all three tailed datasets in the annotated regime on reads whose final exon was only a few bases long immediately upstream of the tail.

Table S32: Percentage of simulated human reads with synthetic poly(A) tails achieving an exact intron chain, with the change in percentage points relative to the untailed datasets (Table 1) in parentheses.

| Reads | Annotation | spearfish | minimap2 | bonefish |
| --- | --- | ---: | ---: | ---: |
| HiFi | none | 94.42 (−0.01) | 93.59 (+0.02) | 93.55 (+0.02) |
| | full | 97.58 (−0.01) | 94.46 (+0.03) | 94.38 (+0.03) |
| ONT, 95% | none | 85.54 (+0.01) | 83.41 (−0.07) | 83.22 (−0.07) |
| | full | 94.51 (0.00) | 90.24 (−0.05) | 89.65 (−0.05) |
| NanoSim cDNA | none | 87.85 (+0.01) | 84.06 (−0.19) | 83.98 (−0.19) |
| | full | 93.80 (0.00) | 86.61 (−0.18) | 86.43 (−0.18) |

### S4 Reads with few intact cores

An LCP core is reproduced identically in a read and in the genome only when both the core and its surrounding local context are error-free. Because a level-3 core spans several consecutive level-2 cores, the probability that its full context survives without errors declines rapidly as the error rate rises. At 90% read accuracy, a read can retain only a handful of intact level-3 cores across its entire length, and some exons may retain none. Rescuing these noisy reads requires a denser seed with a smaller error-free context, activated only on reads that need it so that typical clean reads add no extra lookup time. Below we detail that fallback seed, the multi-pass trigger logic, and two screening steps required for low-anchor chains and multi-copy pseudogenes.

*Pairs of level-2 cores.* An individual level-2 core spans only 7 to 10 bases and occurs far too often to serve as a whole-genome seed. Combining two consecutive level-2 cores that start fewer than 64 bases apart yields a seed specific enough for genome-wide lookup while requiring a shorter error-free stretch than a level-3 core. The index therefore includes a secondary seed table, structured and queried like the level-3 table, mapping each pair's combined label to its genomic positions. To halve the table size, `spearfish` stores a pair only when one fixed bit of its label equals zero (retaining half of all pairs on average) and applies the same bit filter to read pairs before lookup.

*Detecting noisy reads before chaining.* `spearfish` already looks up every level-3 core of a read in both orientations during the first pass, and the fraction of those cores present anywhere in the genome falls predictably with sequencing error rate. `spearfish` flags a read as noisy whenever fewer than one-third of its level-3 cores occur in the genome (evaluated in whichever orientation has more matches), provided at least three cores and at least 1 in 25 of the read's cores match the genome. Reads falling below those floors are unlikely to originate from the reference genome, so querying pairs would only add runtime. For flagged noisy reads, `spearfish` looks up level-2 core pairs alongside level-3 cores and feeds both into locus clustering and chaining. If one orientation has at least five genomic core matches and at least four times as many matches as the opposite orientation, the weaker orientation is skipped.

*Fallback passes.* Some reads exceed the one-third core-match threshold yet still yield poor alignments after the first pass. `spearfish` therefore inspects the first-pass result and runs a second pass using level-2 pairs whenever the first pass yields no hit, a hit with three or fewer anchors, or exon blocks covering less than 60% of the read. Two safeguards bound the runtime of this second pass: `spearfish` raises the occurrence cap from 64 to 256 only when the read passes the genome-origin check above (at least three matching level-3 cores and at least 1 in 25 matching), and skips the second pass entirely for reads of 600 bases or longer with fewer than two matching cores, where pair lookups would be expensive and unlikely to succeed. The second-pass alignment replaces the first only if its exon blocks cover more read bases, provided both passes place the read at the same locus. When the two passes map the read to different loci, read coverage alone cannot identify the better locus, so `spearfish` scores hits from both passes by exon-block alignment (Section 2.7) and ranks them together. A third pass with an occurrence cap of 1,000 runs solely for reads that produced no hit and had no seed below the lower occurrence limits. More repetitive seeds do not help reads whose candidate chains were all rejected. Reads shorter than 30 bases are left unmapped. In the ablation study, level-2 seed pairs contribute 0.03 to 0.50 percentage points of exact intron chains (Section S2).

*Screening one- and two-anchor chains.* When a read's best chain consists of only one or two anchors, chaining score alone cannot distinguish a true locus from a random seed match because both produce identical scores. The distinguishing signal is whether the flanking read sequence continues matching the genome outside the anchors. For such reads, `spearfish` chains a much wider set of candidate loci than the usual eight per orientation: up to 400 loci when the top locus weight is below 80, and up to 48 loci when nearly none of the read's cores appear in the genome (fewer than three, or fewer than 1 in 25, since such reads are unlikely to come from the reference genome and do not warrant a wide search). For each candidate chain, `spearfish` compares the 24 read bases immediately upstream of the first anchor and the 24 bases immediately downstream of the last anchor against the genome across the five nearest diagonals using fast word operations, recording the highest match count per side. Random loci average 6 to 10 matches per side, whereas a true anchor in a read with 10% error yields roughly 14 to 20. `spearfish` retains candidates with at least 24 matches summed across both sides, or at least 14 matches on a single side (accommodating anchors near a read end). The 16 highest-scoring candidates are extended base by base outward until the alignment score drops. Extensions shorter than 30 bases are discarded, and the four longest extensions are built into candidate hits.

*Genes with many processed pseudogenes.* Each retained locus (Section 2.3) produces one chain, and `spearfish` ranks chains from both orientations together by score. Normally `spearfish` converts at most twelve chains per read (selected from chains scoring within 0.7 of the top chain, or 0.5 when the top chain has fewer than 25 anchors) into full alignments. With eight loci per orientation and additional chains within each locus (Section 2.3), this cap binds mainly for reads from large repeat families and during the wide low-anchor search above. For a gene with more than twelve processed pseudogenes, every unspliced pseudogene chain can outscore the parent gene's chain because intron chaining penalties are subtracted only from the spliced chain, pushing the parent gene outside the top twelve. Past the twelfth chain, `spearfish` therefore builds up to two additional chains whenever they contain at least one intron, ensuring the parent gene reaches the locus-selection rule in Section 2.7.

#### S5 Mapping quality model and sensitive mode

The mapping quality described in Section 2.7 comes from two logistic regression models predicting the probability $p = 1/(1 + e^{-z})$ that a primary hit is misplaced, where $z$ is a weighted sum of alignment features. Because a lone hit lacks a competing score lead, lone hits and hits with at least one rival use separate weight vectors (Table S33). The features capture the primary hit's support (anchor count and covered read bases), alignment quality (score per covered base), unexplained read length, whether candidate limits truncated the search, and, when rivals exist, the score lead over the runner-up and the number of competing hits. All logarithms are base 2 with inputs clamped to at least 1. Weights were fitted by logistic regression to annotation-free primary hits across twelve simulated datasets (all five human sets; mouse ONT 95%, HiFi, and NanoSim cDNA; and fly ONT 95%, ONT 90%, HiFi, and NanoSim cDNA), using true-locus placement as the label. The remaining three datasets in Table S34 (mouse ONT 90%, and NanoSim direct RNA for mouse and fly) were held out from fitting.

`spearfish` writes the raw Phred-scaled estimate, $-10 \log_{10} p$ clamped to 0 to 60, to the `cq` tag on each primary alignment. For the reported MAPQ field, estimates of 26 and above are emitted unchanged, while values below 26 are compressed piecewise linearly so that raw estimates of 16, 19, and 23 map to reported qualities of 5, 10, and 20 (matching conventional downstream filtering thresholds). `spearfish` assigns MAPQ 0 to an exact tie between the two best hits and caps MAPQ at 3 for any hit supported by four or fewer anchors covering less than a quarter of the read and fewer than 200 bases (the typical profile of a random match from a non-reference read).

*Sensitive mode (`--sensitive`).* Under `--sensitive`, `spearfish` widens its search on reads that map poorly under the default limits. It builds up to 32 chains per read, lowers the required chain-score fraction to 0.5 (or 0.3 when the top chain has fewer than 25 anchors), retains loci down to 0.2 of the top locus weight for weakly seeded reads, and relaxes the sequence screen for one- and two-anchor candidates during the second seeding pass. To limit runtime overhead, `spearfish` initially builds any chain below the default thresholds without terminal junction extension (Section 2.6), which accounts for most of the time spent building a hit, and rebuilds it in full only if its score is at least 0.9 of the best hit (Table S35).

#### S6 Detailed algorithmic rules

This section collects the exact numerical thresholds, search bounds, and sub-rules omitted from the main exposition in Section 2 so that every stage of the mapper is fully specified.

*Locus pruning and chaining (Section 2.3).* After ranking candidate loci by deduplicated anchor weight, `spearfish` discards loci weighing less than 0.4 of the top locus weight (staying well below 1 so that a read from a multi-copy gene family retains its true locus even if a paralog weighs slightly more; see Section 3.9). When the top locus weighs at least 80 (roughly the weight of four unique cores), `spearfish` retains at most the eight heaviest loci in each orientation. Lighter top loci trigger the wider sequence-based screen in

Table S33: Weights of the two logistic regression models behind `spearfish`'s mapping quality. A positive weight raises the estimated probability that the primary hit is misplaced.

| Feature | Lone hit | Hit with a rival |
|---|---:|---:|
| Constant | −0.0686 | −0.0919 |
| $\log_2$ of the number of anchors | −0.8945 | −1.0917 |
| 25 or more anchors (0 or 1) | −0.0646 | 0.2028 |
| At most two anchors covering under a quarter of the read (0 or 1) | 0.0135 | 0.5917 |
| Candidates left unexamined by the limits (0 or 1) | 0.0307 | 0.8858 |
| Score per covered read base | −0.0732 | −1.0862 |
| Fraction of the read covered | −0.0955 | −1.8019 |
| $\log_2$ of (uncovered read bases + 1) | 0.1885 | 0.0102 |
| $\log_2$ of covered read bases | −0.7233 | 0.9126 |
| $\log_2$ of the score lead over the second hit | n/a | −0.7571 |
| Score lead, capped at 10 | n/a | −0.2173 |
| $\log_2$ of the number of hits, capped at 21 | n/a | 0.2421 |
| Score lead divided by the best score | n/a | 1.6932 |

Section S4. In the chaining recurrence for $f_j$, predecessor $i$ ranges over the 40 anchors immediately preceding $j$ in genomic order that also start earlier on the read, and taking $\min(\ell_j, \Delta q, \Delta t)$ avoids double-counting overlapping anchors. A read gap longer than 3,000 bases on one diagonal adds an extra penalty of 0.01 per base. Individual chaining steps do not recheck the maximum intron length because locus partitioning

Table S34: Primary alignments by mapping quality on simulated reads mapped without an annotation for `spearfish` (sf) and `minimap2`. “Placed” is the percentage of all reads whose primary alignment falls at the true locus. For thresholds of 10 and 30, “right” is the percentage of all reads placed at the true locus with at least that mapping quality, and “wrong” is the number of misplaced reads passing that threshold. A dagger marks the three datasets held out from model fitting.

| Species | Reads | Placed: sf | mm2 | Q≥10: sf right | sf wrong | mm2 right | mm2 wrong | Q≥30: sf right | sf wrong | mm2 right | mm2 wrong |
|---|---|---:|---:|---:|---:|---:|---:|---:|---:|---:|---:|
| human | ONT, 95% | 99.01 | 98.81 | 97.91 | 68 | 98.11 | 98 | 95.31 | 12 | 97.48 | 42 |
| | ONT, 90% | 98.64 | 98.50 | 97.09 | 167 | 97.64 | 149 | 93.31 | 46 | 96.83 | 67 |
| | HiFi | 99.24 | 99.07 | 98.48 | 23 | 98.49 | 19 | 96.94 | 5 | 97.97 | 3 |
| | NanoSim cDNA | 98.52 | 96.20 | 96.95 | 125 | 95.33 | 83 | 90.45 | 9 | 94.50 | 40 |
| | NanoSim dRNA | 99.10 | 98.35 | 97.83 | 78 | 97.53 | 78 | 93.48 | 10 | 96.73 | 32 |
| mouse | ONT, 95% | 99.02 | 98.75 | 98.06 | 83 | 98.14 | 116 | 96.23 | 28 | 97.65 | 63 |
| | ONT, 90% † | 98.67 | 98.43 | 97.43 | 163 | 97.67 | 194 | 94.63 | 51 | 97.05 | 104 |
| | HiFi | 99.27 | 99.01 | 98.55 | 47 | 98.47 | 32 | 97.46 | 8 | 98.07 | 10 |
| | NanoSim cDNA | 98.58 | 95.96 | 97.26 | 131 | 95.22 | 117 | 91.14 | 21 | 94.63 | 65 |
| | NanoSim dRNA † | 99.16 | 98.32 | 98.15 | 125 | 97.64 | 141 | 94.62 | 38 | 97.07 | 83 |
| fly | ONT, 95% | 98.16 | 97.95 | 96.23 | 46 | 96.48 | 117 | 93.57 | 9 | 95.08 | 14 |
| | ONT, 90% | 97.75 | 97.49 | 95.18 | 72 | 95.82 | 137 | 92.31 | 13 | 94.42 | 23 |
| | HiFi | 98.41 | 98.19 | 97.05 | 53 | 96.83 | 82 | 94.67 | 10 | 95.50 | 0 |
| | NanoSim cDNA | 97.56 | 95.21 | 95.31 | 65 | 93.81 | 91 | 89.52 | 11 | 92.65 | 22 |
| | NanoSim dRNA † | 97.81 | 97.10 | 95.89 | 47 | 95.91 | 101 | 92.48 | 7 | 94.90 | 19 |

Table S35: Wider candidate search (`--sensitive`) compared with default `spearfish` settings on annotation-free simulated reads: exact intron-chain recovery (%), true-locus placement (%), and CPU time ratio (32 threads, 500,000 reads).

| Species | Reads | Exact chain: default | sensitive | True locus: default | sensitive | CPU time ratio |
|---|---|---|---|---|---|---|
| human | ONT, 95% | 85.53 | 85.55 | 99.01 | 99.03 | 1.08 |
| | ONT, 90% | 75.43 | 75.49 | 98.64 | 98.72 | 1.06 |
| | HiFi | 94.43 | 94.43 | 99.24 | 99.25 | 1.11 |
| | NanoSim cDNA | 87.84 | 87.88 | 98.52 | 98.56 | 1.04 |
| | NanoSim dRNA | 87.34 | 87.35 | 99.10 | 99.11 | 1.06 |
| mouse | ONT, 95% | 85.92 | 85.95 | 99.02 | 99.05 | 1.08 |
| | ONT, 90% | 75.70 | 75.77 | 98.67 | 98.77 | 1.09 |
| | HiFi | 94.70 | 94.71 | 99.27 | 99.27 | 1.09 |
| | NanoSim cDNA | 88.12 | 88.17 | 98.58 | 98.63 | 1.08 |
| | NanoSim dRNA | 87.78 | 87.80 | 99.16 | 99.18 | 1.07 |
| fly | ONT, 95% | 91.07 | 91.12 | 98.16 | 98.21 | 1.27 |
| | ONT, 90% | 85.15 | 85.27 | 97.75 | 97.87 | 1.26 |
| | HiFi | 96.01 | 96.03 | 98.41 | 98.43 | 1.23 |
| | NanoSim cDNA | 92.24 | 92.26 | 97.56 | 97.58 | 1.18 |
| | NanoSim dRNA | 92.26 | 92.28 | 97.81 | 97.83 | 1.19 |

already bounds consecutive anchor gaps to at most 200,000 bases. To capture tandem duplicates within one locus, `spearfish` also chains the remaining anchors to the left and right of a locus's best chain whenever those anchors weigh at least 0.8 of the best chain's anchors. Across all loci, up to twelve chains scoring at least 0.7 of the top chain are converted into alignments. When the top chain has fewer than 25 anchors, one gained or lost anchor shifts a chain's score by a large fraction, so `spearfish` lowers this threshold to 0.5 (Section S4).

*Junction placement bounds and strand resolution (Section 2.4).* To allow exon boundaries to retract into flanking anchors, `spearfish` sets $t_0$ at the end of the first homopolymer run of the upstream anchor and $t_1$ at the start of the last homopolymer run of the downstream anchor, placing most of both anchors inside the $m$-base placement interval. Forward and backward banded alignments use band half-width $\min(16 + m/8, 40)$ bases. For cDNA reads, `spearfish` resolves strand orientation progressively. If the forward and reverse total junction costs differ by at least 8, it fixes the lower-cost strand before internal-exon recovery (Section 2.5). Otherwise, it runs internal-exon recovery under both strands and keeps whichever strand has the lower final cost (breaking exact ties in favor of the forward strand). Read ends (Section 2.6) are then searched under the chosen strand alone. If a candidate chain has no junctions between its anchors, `spearfish` searches both read ends under both strands and reports the read unspliced without an assigned transcript strand if no terminal junction is found.

*Adaptive gap thresholds and candidate-window parameters (Section 2.5).* A junction is marked *doubtful* when its optimal direct placement cost in Eq. 2 reaches $18 + 0.25m$ (equivalent to three mismatches plus one mismatch per 24 read bases). Let $u$ be the read's median placement cost per placed read base across its junctions (set to 0 for reads with fewer than three junctions, and capped at 0.625). A junction placement is *good enough* once its cost falls below $18 + \max(0.25, u)m$, halting further search. A junction is classified as *hard* when its direct placement cost reaches at least $18 + \max(0.25, 1.5u)m$. The four candidate sources use the following bounds: (1) for level-2 cores, `spearfish` adds a match to a cluster when it follows earlier matches on both the read and the genome, lies within 2,000 genomic bases, and differs in diagonal by less than 30; each window covers its cluster's span padded on both sides by the remaining uncovered read bases (up to 150) plus 12, keeping at most the eight strongest clusters, with singletons evaluated only at hard junctions or when multi-hit clusters are not good enough; (2) annotated exons inside the intron are added directly; (3) for AG…GT splice-site pairs around an unexplained stretch of $k$ read bases, `spearfish` accepts lengths from $k - 8 - s$ to $k + s$ with $s = 2 + k/10$ (since $k$ is estimated from how far the flanking exons extend), allows mismatches at up to one in eight positions, and retains the best four candidates; (4) for short words and approximate scan, `spearfish` requires at least two 8-mers on one diagonal covering at least 14 read bases (in introns up to 100,000 bases), and allows up to 11 edits in 32 bases and 17 edits in 48 bases in Myers’ bit-parallel scan. Tiers 3 and 4 run only at hard junctions that still lack a solution or whose best solution remains above twice the good-enough threshold.

*Terminal extension rounds, margins, and boundary filters (Section 2.6).* Unanchored read ends are evaluated in rounds of at most 400 bases to bound dynamic-programming table size, with AG…GT intervals searched when fewer than 25 bases remain and the approximate scan run when at least 40 bases remain. Three details complete the margin table in Section 2.6: (1) when an annotation is loaded, each unannotated site already includes an unannotated-site penalty of 5 to 20 inside the compared cost (Section 2.8), so the margin of 2 for an unannotated canonical pair in a short intron sits on top of 10 to 40 points of additional penalty (and without an annotation, the annotated-sites row never applies); (2) any terminal exon found solely by the approximate scan (which searches within 6,000 bases) requires a margin of at least 20; and (3) “canonical” in the table denotes GT-AG with standard flanking bases, whereas a GT or AG with an unusual neighboring base uses the semi-canonical margins. For poly(A) detection, `spearfish` scans unexplained end sequence for a run of `A` at the 3′ end or `T` at the 5′ end, scoring $+1$ per tail base and $-3$ per non-tail base and calling a tail once the cumulative score reaches 12. If at least three-quarters of the first 24 remaining bases are a single nucleotide, `spearfish` skips terminal junction search altogether. Each subsequent extension round starts up to 12 exactly matching bases back from where the previous round halted.

*Locus scoring, pre-ranking, non-reference filters, and processed pseudogenes (Section 2.7).* Reads shorter than 30 bases are left unmapped. `spearfish` scores a lone hit by banded exon alignment whenever it has at most three anchors, whenever it is spliced and has fewer than 25 anchors, or (for the chance-match check below) whenever it is unspliced on at most eight anchors with chaining score below 100. Any other lone hit is reported directly without exon alignment. Scored candidates below 100 (equivalent to 50 error-free aligned bases) are normally discarded. Because a noisy read can score below 100 even at its true locus, a read’s best hit is exempt from that 100-point cutoff when it has more than three anchors, subject to an anchor-dependent chance-match check. Because a match scores 2 per base and a random match has probability $1/4$ (2 bits of information), alignment scores sit on a bit scale. Since an alignment can start at $n$ positions on a read of length $n$ and $2G$ positions across both strands of a genome of size $G$, chance matches are expected up to roughly $\log_2(2G) + \log_2 n$ (about 42 for a 1,000-base read on the human genome). With each intron, the downstream exon block can start at a new genomic position, so `spearfish` adds 24 bits per intron to this floor. For a best hit scoring below 100, the score must be at least this floor when supported by four anchors and above zero when supported by five to eight anchors. With nine or more anchors, `spearfish` reports the hit regardless of score. A lone unspliced hit on at most eight anchors with chaining score below 100 is aligned solely for this check. If its score is at least the threshold, `spearfish` reports it with its chaining score without applying the per-base score filter below. Whenever more than eight chains qualify, `spearfish` pre-ranks them before building up to twelve alignments using an alignment-free count of matching read bases: bases inside anchors, bases between consecutive anchors compared along the diagonal of either anchor, and bases beyond the outermost anchors along their diagonals. Because a noisy read with many deletions can be more than a quarter shorter than its exon, when an exon block’s read and genomic lengths differ by more than 64 bases and by more than a quarter of the read length, `spearfish` still aligns the block if the banded dynamic-programming table has at most $2^{17}$ cells, and otherwise marks the block unaligned at a penalty of 20. To remove remaining non-reference chance hits, `spearfish` discards any scored lone hit on fewer than 25 anchors whose score is below 0.25 per covered read base, and discards any hit on four or fewer anchors whose covered read span contains fewer than 35% of the maximum distinct 3-mers possible for its length (capped at the 64 DNA 3-mers). A read from a microsatellite aligns well to its own locus, whereas an unrelated read that contains one matches weakly and over a small part of its length. `spearfish` therefore also discards a best hit on eight or fewer anchors that spans under a quarter of the read, scores under 0.8 per spanned read base, and has two of the four nucleotides making up at least 70% of the spanned read bases. In the processed-pseudogene rule, the sub-interval check accepts the unspliced hit’s read interval as containing the spliced hit’s interval to within 3 bases at each end.

*Annotation-guided rules (Section 2.8).* The unannotated-site penalty in Eq. 2 interpolates linearly with anchor coverage from 5 on clean reads (88% or more of the read covered by anchors) to 20 on noisy reads (63% or less). During internal-exon recovery, when seed-derived windows leave a doubtful junction poorly explained, `spearfish` evaluates annotated exons alone with zero per-exon overhead (instead of 20) and accepts that path only if every resulting junction uses annotated sites or forms a canonical pair shorter than 20,000 bases. Annotated micro-exons shorter than 20 bases are checked at every junction that does not align cleanly by exact extension. At read ends, when 4 to 60 bases remain unexplained, `spearfish` first tests annotated introns starting near the end of the plain extension with per-exon overhead 8 (instead of 20) and accepts a path composed entirely of annotated introns with zero margin provided its cost does not exceed that of the plain extension. Finally, when re-examining a reported junction whose donor and acceptor are both annotated individually but do not form an annotated intron together, every annotated intron within 10 bases at both ends becomes a candidate. For the reported junction and each candidate, `spearfish` aligns the 40 read bases flanking each side against the corresponding exon sequence under unit edit distance, allowing the split point to shift by up to 14 read bases, and moves the junction to the best annotated candidate unless the reported junction aligns with more than 2 fewer edits.

#### S7 Constants

Because `spearfish` fits no parameters to a dataset at runtime, every heuristic threshold and scoring weight is a fixed constant. Table S36 summarizes all primary constants alongside their rationales. Full rule specifications appear in Section S6, fallback-pass thresholds in Section S4, and mapping-quality and `--sensitive` parameters in Section S5. Entries labeled “set by hand” were chosen empirically on the benchmark data without a tighter theoretical derivation. Alignment and splice-site penalties share a common scale on which each matching base is worth 2. All values were selected on the simulated and experimental human and mouse datasets of this study (see Section 4). Section 3.9 and Section 3.10 evaluate their behavior on independent species.

Table S36: Fixed constants of the `spearfish` spliced mapper. Alignment and splice-site penalties are expressed on a common scale where one matching base equals 2.

| Constant | Value | Reason |
| --- | ---: | --- |
| *Index and seeds* | | |
| Maximum indexed occurrences of a level-3 label | 1,000 | Labels more frequent than this are repetitive and provide weak locus evidence. |
| Default occurrence cap for read cores at mapping time | 64 | Same rationale at query time; reads with no hit are retried at 1,000. |
| Occurrence cap when $\geq 1/3$ of a read’s cores exceed 64 in one orientation | 256 | Prevents strand bias for repeat-family reads when one strand has more copies (Section 3.9). |
| Minimum fraction of the top locus weight required to retain a locus | 0.4 | Each read core is counted at most once in each locus’s weight. |
| Loci kept per orientation when the top locus weighs at least 80 | 8 | Heaviest loci passing the weight filter. |
| Anchor weight for a core of $\ell$ read bases with $n$ genomic occurrences | $\min(\ell, 40)/(1 + \ln n)$ | Longer and rarer cores are stronger evidence for a locus. |
| Top locus weight below which loci are screened by sequence | 80 | About four unique cores; below this, weight cannot rank loci (Section S4). |
| Predecessors examined per anchor in chaining | 40 | Set by hand. |
| *Chaining* | | |
| Maximum intron length | 200,000 | Default value; configurable by command-line option. |
| Minimum excess genomic advance ($d$) for an intron step | 40 | Smaller genomic skips are penalized linearly as indels. |
| Intron chaining penalty for length $d$ | $6 + 0.5 \log_2 d$ | Nearly flat growth so long introns are not avoided. |
| Indel chaining penalty, per base | 0.5 | Grows linearly with indel length. |
| Shortest genomic skip always reported as an intron | 60 | In experimental human and mouse reads, skips of 30 to 59 bases are almost never annotated introns. |

| Constant | Value | Reason |
| --- | ---: | --- |
| Shortest skip reported as an intron with GT/GC donor and AG acceptor | 40 | Compact genomes such as fly have many 40 to 59 base introns (Section 3.9). Annotated introns under 60 bases are always reported. |
| Minimum fraction of annotated introns under 60 bases to enable the 40 to 59 base rule with an annotation | 1% | Human and mouse annotations fall below 1%, where short skips are nearly always deletions. |
| *Alignment and splice sites (Section 2.4)* | | |
| Mismatch penalty | 6 | Set by hand; equivalent to three matching bases. |
| Gap opening penalty | 4 | Set by hand. |
| Deleted base; inserted base penalty | 2; 4 | An inserted read base also lacks a matching base, adding 2 to the per-base gap penalty. |
| Canonical GT donor or AG acceptor | 0 | |
| Semi-canonical GC donor | 11 | Second most common eukaryotic donor dinucleotide. |
| AT donor and AC acceptor of an AT-AC intron, each | 14 | Rare; penalized per site so hybrid GT-AC pairs do not have a low cost. |
| Any non-canonical splice dinucleotide | 26 | Reported only when sequence evidence clearly favors it over nearby canonical sites. |
| Canonical site with an unusual neighboring base | 5 | Matches the flanking-base option of `minimap2`. |
| *Doubtful junctions and unanchored internal exons (Section 2.5)* | | |
| Placement cost threshold for a doubtful junction | $18 + 0.25m$ | Well-placed junctions on accurate reads fall below this; $m$ is the number of placed read bases. Three mismatches plus one per 24 bases. |
| Good-enough threshold; hard-junction threshold ($u$: read median junction cost per base) | $18 + \max(0.25, u)m$; $18 + \max(0.25, 1.5u)m$ | Adapt to the read's error rate so `spearfish` does not run every search tier at every junction of a noisy read. |
| Cap on $u$ | 0.625 | Caps slope growth so that when most junctions of a read are poor, the median does not mask a missing exon. |
| Fixed overhead per inserted exon window (besides its two splice sites) | 20 | Ensures an exon is added only when the aligned read bases it adds exceed this penalty. |
| Shortest exon sought by AG…GT scan in introns over 20,000 bases | 10 | In introns longer than 20,000 bases, random matches under 10 bases outnumber true micro-exons. |
| Short-word search: word length, maximum intron, minimum read bases on one diagonal | 8; 100,000; 14 | Set by hand. |
| Bit-parallel approximate scan: maximum edits in 32 and 48 read bases | 11; 17 | Permissive because hits only propose candidate windows for the path solver. |
| *Read ends (Section 2.6)* | | |
| Maximum unanchored end bases solved per round | 400 | Bounds the table of one solve. |
| Penalty per unaligned (soft-clipped) base | 2 | Equals the value of one matching base. |
| Acceptance margin for a terminal junction with annotated sites | 4 | See Section 2.6 for why this exceeds the next row's 2. |
| Acceptance margin, canonical (GT-AG): intron under 20,000; longer | 2; 16 | See table in Section 2.6. |
| Acceptance margin, semi-canonical (GC-AG or AT-AC): intron under 20,000; longer | 16; 32 | Chance matches grow with the span searched. |
| Unexplained bases below which the AG…GT splice-site scan runs | 25 | Longer terminal stretches usually contain a level-2 seed. |
| Minimum unexplained bases triggering approximate scan; reach; margin | 40; 6,000; 20 | Shorter stretches cannot be separated reliably from chance matches. |

| Constant | Value | Reason |
| --- | ---: | --- |
| Exact-matching bases retracted before an additional extension round | 12 | Prevents chance exon-intron boundary matches from locking a shifted junction. |
| Window examined for a homopolymer end; minimum single-base fraction | 24; 3/4 | Low-complexity ends match by chance at many sites. |
| Poly(A)/poly(T) tail detector: match score; mismatch penalty; threshold | 1; −3; 12 | Unexplained end bases are counted only up to the detected tail start. |
| *Choosing among loci (Section 2.7)* | | |
| Minimum alignment score of a reported hit | 100 | 50 aligned bases without an error; applied to hits whose blocks are aligned. |
| Maximum score advantage within which a spliced hit is preferred over an unspliced rival | 10% | Section 3.5. |
| Chains built per read; fraction of top chain's score required (≥25 anchors; fewer) | 12 (+2 spliced); 0.7; 0.5 | With few anchors, one anchor shifts a chain's score by a large fraction (Section S4). |
| Additional chains within a locus: required fraction of the best chain's anchor weight | 0.8 | A nearby copy of the chained sequence weighs nearly as much as the best chain. |
| Qualifying chains above which they are ranked by matching bases before building | 8 | The chaining scores of near-identical copies are nearly equal (Section 2.7). |
| Anchors below which a lone spliced hit is scored by exon alignment | 25 | A chance match rarely has this many anchors. |
| Minimum score per covered read base of a scored lone hit | 0.25 | A true hit scores near 2 per base before errors. |
| Best hit below the minimum score: maximum anchors requiring the chance-match floor; requiring a positive score | 4; 8 | Chance matches rarely have more anchors. |
| Chance-match floor for a read of $n$ bases on a genome of $G$ bases; added per intron | $\log_2(2G) + \log_2 n$; 24 | Bits needed to name a position in the genome and in the read; 24 bits for the start of the next block. |
| Lone unspliced hit aligned for the chance-match test: maximum anchors; chaining score below | 8; 100 | Colinear anchors in a tandem repeat can form a chain even when the intervening read sequence does not match. |
| Exon block with unequal lengths aligned for scoring: banded table up to | $2^{17}$ cells | A short block is fast to align even when its read and genomic lengths differ widely. |
| Low-complexity filter for hits on four or fewer anchors: distinct 3-mers required | 35% | Simple repeats match the genome at many unrelated places. |
| Weak partial hit in a two-nucleotide stretch, discarded: maximum anchors; read fraction spanned below; score per spanned base below; share of the two most common nucleotides | 8; 1/4; 0.8; 70% | A read that only contains a microsatellite matches copies of it weakly and in part. |
| Reported mapping quality for model estimates of 16; 19; 23; 26 and above | 5; 10; 20; unchanged | Matches the thresholds used with other mappers (Section 2.7, Section S5). |
| Mapping-quality limit for a hit on four or fewer anchors covering under a quarter of the read and under 200 bases | 3 | The typical chance match of a read from elsewhere. |
| *Optional annotation (Section 2.8)* | | |
| Penalty for an unannotated site: clean read; noisy read | 5; 20 | Errors near a junction make shifted sites near annotated ones fit by chance. |
| Anchor coverage defining a clean read; a noisy read | 88%; 63% | Penalty interpolates linearly between. |
| Annotated site with another annotated site of the same kind nearby: distance; largest motif cost assigned | 30; 5 | Of two annotated sites a few bases apart, the one with the standard splice motif is correct more often. |

| Constant | Value | Reason |
| --- | ---: | --- |
| Anchor coverage at which that cost is zero; at which it is full | 88%; 75% | Interpolates linearly between. Set on simulated human reads. |
| Longest annotated exon checked at every inexact junction | 19 | A micro-exon aligned as a short insertion has too small a penalty to mark the junction doubtful. |
| Maximum unexplained end bases for trying annotated introns alone | 60 | Set by hand. |
| Per-exon overhead: annotated exons alone between anchors; annotated introns at a read end | 0; 8 | A known exon needs less evidence than one inferred from the read (default 20). |
| Strand fixed before internal-exon search when the strands’ junction costs differ by | 8 | Set by hand. |
| Junction of two annotated sites: distance at each end to a candidate annotated intron; edits by which the read must favor the reported junction | 10; 2 | Near a true intron, a shifted pair of annotated sites fits by chance. |
| Read bases compared on each side of such a junction; range of the split point | 40; 14 | Set by hand. |

#### S8 Command lines

Every mapper was executed on 32 threads using the preset specified by its documentation for each sequencing technology and default values for all other options (Table S37). `R` denotes the read file, `G` the genome FASTA, `I` the tool’s index, and `A` the annotation (BED12 for `spearfish`, `minimap2`, and `bonefish`, and GTF for `uLTRA`). Bracketed flags were added in annotation-guided runs. In `spearfish`, `--preset ont-drna` fixes the transcript strand to the read’s own orientation because direct RNA reads are sequenced directly from native mRNA. For the introns-only row of Table S28, `A` was a six-column BED file with one annotated intron per line (sequence, intron start, intron end, name, score, strand), passed to `spearfish` with `-a` and to `minimap2` with `--junc-bed`.

Table S37: Exact command lines used in all benchmarks. Indexes for `minimap2` and `bonefish` were built with `-d` and the corresponding preset (`-x splice`, `-x splice:hq`, or `-x splice -uf -k14` for `minimap2`, and `-x cdna` or `-x rna` for `bonefish`, whose two index presets have different names from its mapping presets: the `cdna` index serves both `-x splice` and `-x splice:hq`).

| Tool, reads | Command |
| --- | --- |
| `spearfish`, index | `spearfish index --genome G -o I -t 32` |
| `spearfish`, cDNA and PacBio | `spearfish map-spliced I R -t 32 [-a A] --paf -` |
| `spearfish`, direct RNA | `spearfish map-spliced I R -t 32 --preset ont-drna [-a A] --paf -` |
| `spearfish`, base level | same as above with `--base-level affine` |
| `minimap2`, ONT cDNA | `minimap2 -x splice -c --secondary=no -t 32 [--junc-bed A] I R` |
| `minimap2`, direct RNA | `minimap2 -x splice -uf -k14 -c --secondary=no -t 32 [--junc-bed A] I R` |
| `minimap2`, HiFi and PacBio | `minimap2 -x splice:hq -c --secondary=no -t 32 [--junc-bed A] I R` |
| `bonefish`, ONT cDNA | `bonefish -x splice -c --secondary=no -t 32 [--junc-bed A] I R` |
| `bonefish`, direct RNA | `bonefish -x rna -c --secondary=no -t 32 [--junc-bed A] I R` |
| `bonefish`, HiFi and PacBio | `bonefish -x splice:hq -c --secondary=no -t 32 [--junc-bed A] I R` |
| `uLTRA`, index | `uLTRA index G A I/` |
| `uLTRA`, ONT | `uLTRA align G R out/ --index I/ --ont --t 32` |
| `uLTRA`, HiFi and PacBio | `uLTRA align G R out/ --index I/ --isoseq --t 32` |
| `spearfish`, for quantification | `spearfish map-spliced I R -t 32 [--preset ont-drna] [-a A] --secondary 4 --no-qualities --no-unmapped --bam X.bam` |
| `oarfish` | `oarfish --genome-alignments X.bam --annotation A.gtf --genome-fasta G -o X -j 32` |

Table S38: Experimental sequencing datasets evaluated in this study. The SG-NEx dataset is described in [24].

| Read set | Source | Protocol | Reads | Mean length |
|---|---|---|---:|---:|
| Human PCR cDNA (UHRR) | ONT open data, `UHRR_HG002_2026.06` | ONT R10.4.1, kit PCS114 | 100,000 | 1,914 |
| Human PCR cDNA (LB) | SRR30947471 | ONT PCR cDNA, cell line H1975 (LongBench), adapters removed | 59,694 | 715 |
| Human direct RNA | ONT open data, `UHRR_HG002_2026.06` | ONT RNA004 | 120,000 | 1,196 |
| Human PacBio | SG-NEx, K562, replicate 7, run 1 | PacBio Iso-Seq, Sequel II | 100,000 | 3,673 |
| Mouse PCR cDNA, short | SRR30838346 | ONT R10.4.1 PCR cDNA | 200,000 | 634 |
| Mouse cDNA, Q$\geq$10 | SRR34326024 | ONT R10.4.1, SMART-Seq cDNA with UMIs, adapters left on | 200,000 | 1,308 |
| Mouse direct RNA | SRR36616554 | ONT RNA004, unfiltered | 200,000 | 1,201 |
| Mouse direct RNA, Q$\geq$10 | SRR36616554 | same run, reads of mean quality 10 or more | 200,000 | 1,408 |
| Mouse direct RNA, muscle | SRR40349758 | ONT RNA004, pass reads | 200,000 | 923 |
| Mouse PacBio | ERR14205080 | PacBio Kinnex, segmented reads | 200,000 | 2,052 |
| Mouse Kinnex FLNC | ERR17701898 | PacBio Kinnex, full-length non-chimeric reads | 200,000 | 1,397 |
| Zebrafish PacBio | SRR32588715 | PacBio Iso-Seq, Sequel II, adult liver | 100,000 | 4,270 |

#### S9 Read sets

Table S38 summarizes the twelve experimental sequencing datasets. To ensure exact reproducibility from public archives, each dataset consists of the initial reads taken in file order from the listed accession.

Simulated datasets consist of 500,000 reads each drawn from annotated transcripts with log-normal expression weights ($\sigma = 1.5$) and equal sense and antisense strand proportions so that every read has exact ground-truth genomic coordinates. PBSIM3 datasets were simulated with `--strategy trans`, using `ERRHMM-ONT-HQ` at 0.95 or 0.90 mean accuracy for ONT and `QSHMM-RSII` with ten passes followed by `ccs --min-rq 0.99` for HiFi. Trans-NanoSim (version 3.2.3) datasets used error models trained on the experimental human PCR cDNA (UHRR) and human direct RNA sets above, sharing the transcript abundance profile of the 95% PBSIM3 dataset and excluding unaligned reads, intron retention, and poly(A) tails. Mouse, *D. melanogaster*, and zebrafish simulations used the same error models. Fly and zebrafish transcript sequences were extracted from the genome according to the Ensembl annotation. Because Trans-NanoSim's read-name parser does not support underscores in transcript IDs, 163 fly transcripts containing an underscore were omitted from the Trans-NanoSim runs.

#### S10 Base-level alignments

When invoked with `--base-level`, `spearfish` computes base-to-base CIGAR alignments inside every exon block (Section 2.9). To verify that these on-demand alignments match the quality of full base-level aligners such as `minimap2`, Table S39 compares two summary statistics across all simulated and experimental datasets: edits per 100 alignment columns and total insertion and deletion runs (in millions). On simulated reads, edit rates between `spearfish` and `minimap2` agree within 0.04 edits per 100 columns. On experimental reads, `spearfish` has an equal or lower edit rate on ten of the eleven datasets. Because different aligners soft-clip different amounts of noisy read-end sequence, edit rates are averaged over slightly different subsets of read bases and a lower edit rate alone does not imply a superior alignment.

Table S39: Base-level alignment statistics without an annotation: edits per 100 alignment columns (first three numeric columns) and total insertion and deletion runs in millions (last three numeric columns).

| Reads | Edits: spearfish | minimap2 | bonefish | Indel runs: spearfish | minimap2 | bonefish |
|---|---:|---:|---:|---:|---:|---:|
| Simulated ONT, 95% | 4.32 | 4.33 | 4.35 | 12.73 | 12.72 | 12.72 |
| Simulated ONT, 90% | 8.56 | 8.59 | 8.65 | 25.02 | 25.01 | 24.99 |
| Simulated HiFi | 0.35 | 0.34 | 0.34 | 2.74 | 2.60 | 2.60 |
| Simulated NanoSim cDNA | 2.40 | 2.41 | 2.41 | 6.54 | 6.53 | 6.53 |
| Simulated NanoSim dRNA | 2.77 | 2.73 | 2.73 | 6.49 | 6.43 | 6.43 |
| Human PCR cDNA (UHRR) | 1.92 | 2.09 | 2.11 | 0.59 | 0.61 | 0.61 |
| Human PCR cDNA (LB) | 2.27 | 2.39 | 2.40 | 0.27 | 0.27 | 0.27 |
| Human direct RNA | 2.31 | 2.33 | 2.33 | 1.27 | 1.26 | 1.26 |
| Human PacBio | 0.31 | 0.34 | 0.35 | 0.44 | 0.40 | 0.40 |
| Mouse PCR cDNA, short | 2.63 | 2.75 | 2.76 | 1.11 | 1.13 | 1.13 |
| Mouse cDNA, Q$\geq$10 | 0.95 | 1.14 | 1.15 | 0.85 | 0.89 | 0.88 |
| Mouse direct RNA | 2.03 | 3.95 | 3.97 | 1.52 | 1.85 | 1.84 |
| Mouse direct RNA, Q$\geq$10 | 1.67 | 1.69 | 1.70 | 1.75 | 1.74 | 1.74 |
| Mouse direct RNA, muscle | 1.76 | 1.93 | 1.93 | 1.07 | 1.08 | 1.08 |
| Mouse PacBio | 0.29 | 0.30 | 0.30 | 0.71 | 0.68 | 0.68 |
| Mouse Kinnex FLNC | 0.26 | 0.22 | 0.22 | 0.41 | 0.39 | 0.39 |
